# Beyond cyclin D1: an *ADAM17*-associated transcriptional programme in t(11;14) multiple myeloma replicated across four cohorts

**DOI:** 10.64898/2026.12.24.776622

**Authors:** Alessandro Andriano, Cirino Botta, Giulia de Martino, Gabriele De Pascali, Vanessa Desantis, Giuseppe Dicuonzo, Federico Spataro, Gregorio Barilà, Antonio Giovanni Solimando

## Abstract

**Background:** Multiple myeloma (MM) with t(11;14) is defined by cyclin D1 deregulation and frequent BCL2 dependence, and its plasma cells retain transcriptional features of earlier B-cell differentiation. Whether the subgroup also carries a reproducible transcriptional programme that is not merely a reflection of that differentiation state, extending to chromatin regulation, intracellular trafficking and membrane protein processing, is incompletely characterised. It is also unclear whether differences measured in bulk samples originate in the plasma cells themselves or in contaminating cells.

**Methods:** We analysed 70 transcripts in 767 MMRF CoMMpass expression profiles. Expression structure was derived without cytogenetic or clinical labels in 511 profiles and projected onto 256 holdout profiles. Gene-wise and genotype-by-expression models were adjusted for recurrent lesions, age, sex and ISS stage (n=651). Six prespecified associations were tested in three independent cohorts: GSE222727 (n=98, *CCND1*-high proxy), GSE116294 (n=50, FISH-defined t(11;14)) and GSE2658 (n=414, CD-1/CD-2 subgroups). Compartment-resolved analyses used baseline single-cell RNA-sequencing data from CoMMpass (patient-level pseudobulks; plasma cells from 174 patients, 35 with a *CCND1* translocation). A separate institutional audit assessed the availability of linked cytogenetic and plasma-cell ADAM17 measurements.

**Results:** In the CoMMpass holdout (216 cases, 47 t(11;14)-positive), a 28-transcript module containing *CREBBP*, *ADAM17* and *GABARAPL1* was associated with t(11;14) (1.00 training SD; 95% CI, 0.75 to 1.25), and the association persisted after removal of *CCND1* and these three genes (0.56 SD; 95% CI, 0.26 to 0.86). Thirty-two of 70 transcripts differed by genotype, including increased *ADAM17* (1.04 SD; 95% CI, 0.84 to 1.24) and decreased *GPRC5D* (−0.51 SD; 95% CI, -0.73 to -0.29) and *TNFRSF17* (BCMA) (−0.41 SD; 95% CI, -0.61 to -0.21). Across the three external cohorts, increased *ADAM17* (pooled 1.00 SD; 95% CI, 0.51 to 1.49), *CREBBP* and *GABARAPL1* and decreased *NCAM1* and *GPRC5D* (−1.02 SD; 95% CI, -1.35 to -0.68) replicated, including with FISH-defined genotype, whereas the reduction in *TNFRSF17* did not (pooled -0.08 SD; 95% CI, -0.29 to 0.13). Increased *ADAM17* persisted after adjustment for a B-cell-like expression score in two of three cohorts. Single-cell plasma-cell pseudobulks confirmed the bulk findings: all six transcripts differed in the same direction, including *ADAM17* (log2 fold change, 0.57; 95% CI, 0.34 to 0.79). *ADAM17* was also expressed in other compartments, most highly in myeloid cells, but no testable transcript differed by genotype outside plasma cells. Paired contrasts with other compartments supported plasma-cell specificity for *ADAM17*, *GABARAPL1*, *CREBBP* and *NCAM1*; for *GPRC5D* and *TNFRSF17* it was not established. t(11;14) plasma cells expressed more B-cell genes, including *MS4A1* (CD20) and *CD79A*. The institutional archives did not permit a verified patient-level genotype-protein comparison.

**Conclusions:** Across four cohorts, t(11;14) MM carries a reproducible transcriptional programme beyond cyclin D1, with increased ADAM17, CREBBP and GABARAPL1 and reduced GPRC5D and NCAM1 (CD56), only partly explained by its B-cell-like state, whereas BCMA transcript abundance showed no consistent association. These findings prioritise protein-level studies of ADAM17-dependent ectodomain processing and, as a separate question, prospective measurement of GPRC5D surface density in t(11;14) disease. Single-cell data from CoMMpass, the parent study of the discovery matrices, support preferential plasma-cell attribution of the ADAM17-associated programme, without excluding residual contamination, but are not an independent replication.

## Background

Recurrent immunoglobulin heavy-chain (*IGH*) translocations are central to the molecular classification of multiple myeloma (MM).^1^ In t(11;14)(q13;q32) MM, juxtaposition of *CCND1* with *IGH* regulatory elements deregulates cyclin D1. This subgroup is clinically heterogeneous and includes malignant plasma cells that retain transcriptional and epigenetic features of earlier B-cell differentiation, which have been linked to BCL2 dependence, although the translocation alone does not determine sensitivity to BCL2 inhibition.^2,3^ Genomic profiling of venetoclax-treated patients has further implicated RAS signalling and anti-apoptotic pathways in resistance.^4^

Whether t(11;14) also reshapes programmes beyond cyclin D1 and BCL2, such as chromatin regulation, intracellular trafficking and membrane protein processing, is less clear. The question is not only descriptive. Because t(11;14) plasma cells retain features of earlier B-cell differentiation, any transcript that differs by genotype may simply track that differentiation state, and separating a programme that survives adjustment for it from one that does not determines whether the subgroup has regulatory features of its own. In MM, CBP and p300 sustain the IRF4 transcriptional network,^5,6^ the ATG8-family protein GABARAPL1 associates with autophagic vesicles,^7^ and the sheddase ADAM17, which releases the ectodomains of membrane proteins, emerged in our earlier work as a central regulator of the myeloma sheddome.^8^ Such processing also bears on the surface abundance of antigens targeted by immunotherapy, a downstream question that transcript measurements alone cannot settle. Transcript abundance is the first level at which candidate markers of this kind can be screened across large annotated cohorts, and it is also the level at which their limits are clearest: it bounds, but does not establish, antigen density at the cell surface.

Two kinds of genotype association can be distinguished in expression data. A translocation may shift the average abundance of several transcripts, identifying programmes enriched in a subgroup; alternatively, it may change the relationship between transcripts, pointing to context-dependent regulation. Neither establishes mechanism in observational data, and both require replication in independently profiled patients.

Here we asked whether t(11;14) MM carries a transcriptional programme that reproduces across independently profiled and differently annotated cohorts, and whether it persists after adjustment for a B-cell-like expression score. We characterised the expression structure of a 70-transcript panel in the MMRF CoMMpass study^1^ without using cytogenetic labels, evaluated fixed expression-derived scores in an internal holdout, systematically examined gene–lesion associations and genotype-dependent transcript relationships, and tested selected gene-level associations in three independent cohorts: an RNA-sequencing cohort from a proteogenomic study of newly diagnosed MM, in which a CCND1 expression proxy was used,^9^ an array cohort with FISH-defined t(11;14)^10^ and an array cohort annotated by molecular subgroup.^11^ Because several of these transcripts, *ADAM17* in particular, are also expressed by other bone marrow cells, a difference measured in bulk CD138-enriched samples could arise either in plasma cells or in contaminating cells. We therefore used CoMMpass single-cell RNA-sequencing data to determine whether the bulk findings are reproduced in plasma cells alone and whether the same transcripts vary with genotype in any other compartment. We also assessed the feasibility of orthogonal replication in the institutional Baccelli cohort without treating unlinked protein and genotype records as paired observations.

## Methods

### Study population and molecular annotation

This retrospective secondary analysis used clinical, cytogenetic and processed gene-expression data derived from the MMRF CoMMpass study (NCT01454297). The parent study and its molecular profiling procedures have been described by Skerget et al.^1^ Unique public CoMMpass identifiers were used to link expression matrices with clinical and cytogenetic data. Positive and negative cytogenetic annotations were retained; missing or indeterminate values were not imputed. The six lesions considered were t(11;14), gain(1q21), t(4;14), del(17p13), t(14;16) and t(14;20). The available 1q annotation did not distinguish gain from amplification.

The clinical matrix contained 1,143 unique patient identifiers. The second expression matrix contained 1,156 records; 767 had complete measurements for the 70-transcript set, including 754 linked to the clinical matrix. Multivariable analyses required complete expression data and complete clinical and cytogenetic covariates (n=651). The overlapping 19-transcript matrix provided an additional comparison (n=679). The precise RNA expression units, data release and sampling time points of the derived expression matrices could not be independently established; analyses were therefore conducted separately within each matrix. The parent study population comprised newly diagnosed patients, but the baseline origin of every derived expression record remains to be confirmed.

For annotation sensitivity, we used the available IA21 molecular marker file (dated 9 June 2023). Records labelled Baseline were retained. A negative *CCND1* rearrangement annotation was coded as negative; a positive *CCND1* rearrangement with an *IGH* partner was coded as positive. Other partners, ambiguous records and patients with discordant duplicate baseline calls were excluded. The original clinical t(11;14) annotation was compared with IA21 in paired informative cases. Regression models were repeated replacing the original t(11;14) variable with the IA21 call, retaining other covariates from the clinical matrix. Informative FISH results were used for a separate descriptive concordance assessment. These comparisons do not constitute replication in an independent cohort.

### Expression preprocessing and statistical analysis

Analyses were restricted to transcripts available in the two processed expression matrices, which contain measurements related to plasma cell phenotype, adhesion, signalling and therapeutic targets. The 70-transcript set was obtained by removing duplicate gene representations, excluding JAM-family measurements (a panel-selection decision made in the context of a separate research question) and excluding genes with fewer than 500 informative observations, zero variance or negative recorded values. The available gene set was not selected by a genome-wide variance or differential-expression procedure. Source aliases, exclusions and complete gene membership are documented in the analysis code. For the gene-wise analyses, recorded values were transformed as log2(x+1), centred and scaled using the population standard deviation within the corresponding expression matrix. Zero values were retained as recorded. In sensitivity analyses, each transcript was transformed to inverse normal scores using average ranks and standardised. For analyses based on a discovery and holdout split, all centring, scaling and score weights were instead estimated in the discovery subset and applied unchanged to the holdout subset.

Four groups of procedures are reported in full in the Supplementary methods and summarised where their results appear: the expression-only dimension reduction and the construction of weighted coexpression modules from which the fixed scores were derived,^12^ the sensitivity analyses covering cohort definition, missingness and the choice of multiplicity family under Benjamini–Hochberg control,^13^ the joint-expression and genotype-dependent transcript models, and the provenance of the clinical annotation and survival endpoints. For every analysis block the primary multiplicity family is prespecified and named where the corresponding results are reported. Secondary families are given alongside it, and where an adjusted p value differs between families both values are stated rather than the more favourable one alone.

### Analyses within the t(11;14) subgroup

Among t(11;14)-positive patients, the association of each transcript with gain(1q21) was estimated using the covariates that varied within this subgroup. The analysis was repeated in IA21-defined cases. In the complete clinical cohort, a t(11;14)-by-gain(1q21) interaction term was included in separate models for each of the 70 transcripts. This distinguished formal effect modification from differences in significance between strata.

Within t(11;14) cases, residuals from covariate-adjusted linear models were used to calculate Spearman correlations between *BCL2* expression and each of the other 69 transcripts. Separate full-cohort models included a continuous *BCL2*-by-t(11;14) interaction for each of these outcomes. Multiplicity adjustment was performed separately for the 70 within-genotype associations, 70 gain(1q21) interaction tests, 69 residual correlations and 69 *BCL2* interaction tests.

### External gene-level replication using CCND1 expression

The principal associations were tested in the RNA-sequencing component of the proteogenomic study of Ramberger et al.^9^ (GEO GSE222727). Gene-level RSEM estimates (transcripts per million, TPM) were obtained from GEO for the 122 samples with deposited files, and the 98 samples annotated as multiple myeloma at diagnosis were retained; plasma cell leukaemia, relapse, MGUS and unannotated samples were excluded. Gene identifiers were mapped to symbols with MyGene.info. Because patient-level cytogenetic calls could not be linked to the deposited RNA data, a transcriptional proxy for t(11;14) was used: a two-component Gaussian mixture model was fitted to log2(TPM+1) *CCND1* values, and samples assigned to the high-expression component (posterior probability >0.5) were classified as *CCND1*-high (t(11;14)-like), a proxy rather than a cytogenetically confirmed genotype. *CCND2* and *MS4A1* expression were examined as supporting features. In a sensitivity analysis, samples with spiked *FGFR3* expression (above the upper quartile plus three interquartile ranges), consistent with t(4;14), were removed from the comparison group.

Each transcript was log2(TPM+1)-transformed and standardised across the 98 samples, and group differences were estimated as unadjusted mean differences in SD units with Welch 95% CIs. Six associations were specified as primary from the CoMMpass results before the external replication estimates were computed (increased *ADAM17*, *CREBBP* and *GABARAPL1*; decreased *NCAM1*, *TNFRSF17* and *GPRC5D*) and were corrected together by the Benjamini–Hochberg procedure; ten further transcripts named in the CoMMpass results were analysed as secondary, with correction across all 16. The *GABARAPL1*–*ADAM17* relationship was assessed with an ordinary least-squares model containing a *GABARAPL1*-by-group interaction and HC3 standard errors. Clinical covariates were not linked for adjustment, and CCND1 itself could not be evaluated independently because it defined the groups. Replication was limited to selected gene-level contrasts and the candidate interaction; M1 membership, loadings and fixed scores were not tested externally. Quantitative CoMMpass coefficients were available in the supplied comparison for seven transcripts only; qualitative direction or significance codes were retained separately and excluded from quantitative comparisons.

### Replication in cytogenetically and molecularly annotated cohorts

Two further public cohorts with genotype annotation were analysed in the same way. GSE116294^10^ comprises RMA-normalised Affymetrix profiles of purified bone marrow plasma cells annotated by FISH; the 50 patients with MM (12 with t(11;14), 38 other) formed the primary comparison, and the 15 patients with plasma cell leukaemia were added in a sensitivity analysis. GSE2658^11^ comprises MAS5-normalised Affymetrix U133 Plus 2.0 profiles of CD138-enriched plasma cells from newly diagnosed MM annotated with the molecular subgroups of Zhan et al.; the CD-1 and CD-2 subgroups, which comprise cases with *CCND1* or *CCND3* translocations, were compared with all other subgroups (88 versus 326 patients). The 145 samples with a predominant myeloid signature, which were not assigned to subgroups in the original study, were excluded from the primary analysis and retained in a sensitivity analysis; CD-1 and CD-2 were also analysed separately. Signals were log2-transformed (MAS5 values floored at 1), identifiers were mapped to gene symbols with Ensembl BioMart, keeping unambiguous mappings, and the probe or gene with the highest mean signal was retained for each symbol.

In each cohort, transcripts were standardised across the analysed samples, and the six primary and ten secondary transcripts were compared between groups as described above. Estimates from the three external cohorts were pooled by DerSimonian–Laird random-effects meta-analysis, with heterogeneity summarised by I²; CoMMpass estimates were displayed for comparison but not pooled. The *GABARAPL1*-by-group interaction on *ADAM17* was estimated in each cohort with the model described above.

To assess whether genotype-associated differences reflected the B-cell-like differentiation state of t(11;14) disease,^2,3^ a B-like score was calculated as the mean standardised expression of *MS4A1*, *CD79A*, *CD79B*, *CD19*, *PAX5*, *VPREB3* and *CD22*, a marker set chosen for this analysis. The t(11;14) coefficients for *ADAM17*, *GABARAPL1*, *CREBBP*, *NCAM1*, *GPRC5D* and *TNFRSF17* were estimated by ordinary least squares with HC3 standard errors, with and without the score as a covariate. Genome-wide differences were estimated in the Ramberger cohort (genes with median log2(TPM+1) ≥1) and in GSE2658 (genes with median log2 signal ≥7) by Welch tests with Benjamini–Hochberg correction, and concordance between the two cohorts was summarised by the Spearman correlation of gene-wise effects. *BCL2*, *BCL2L1* and *MCL1* and the log2 ratios *BCL2*/*MCL1* and *BCL2*/*BCL2L1* were compared between groups in the same way. Within t(11;14) cases, the Spearman correlation between *ADAM17* and *GPRC5D* was estimated with Fisher-z 95% CIs.

### Single-cell analysis of the CoMMpass cohort

We analysed the processed discovery-cohort single-cell RNA-sequencing object of the MMRF Immune Atlas,^14^ downloaded from Zenodo (doi:10.5281/zenodo.11150168). Analyses were restricted to singlets from the first sampled visit (operational baseline) and used the original cell annotations. Patients were grouped by the binary *CCND1* translocation call derived from whole-genome sequencing in the CoMMpass molecular annotation,^1^ referred to here as t(11;14); missing or unqualified calls were excluded and were not treated as negative. The patient was the unit of analysis throughout: raw counts were summed by patient and major compartment (plasma, myeloid, T/NK, mixed B/erythroid, erythroid and fibroblast), and a patient–compartment required at least 20 cells.

To establish whether the bulk differences originate in plasma cells or in contaminating cells, the six primary transcripts were compared in plasma-cell pseudobulks with trimmed mean of M values (TMM) normalisation,^15^ expression filtering and limma-voom with empirical Bayes moderation,^16^ without clinical or cytogenetic covariates. This plasma-cell comparison was the primary single-cell analysis, and its primary multiplicity family comprised the six genes (Benjamini–Hochberg), corresponding to the six associations of the primary external family. All wider families described below are secondary; for transcripts whose significance depends on the family, both q values are reported. The same genotype comparison was then repeated separately within every other compartment, for each transcript that passed the expression filter there (secondary families: six compartment tests for *ADAM17* and 30 planned gene–compartment tests, including plasma cells, for the other five transcripts). To test directly whether genotype effects differed between compartments, the within-patient difference in log2(CPM+0.5) between plasma cells and each other compartment was regressed on genotype with HC3 standard errors (correction across five comparisons for *ADAM17* and 25 for the other transcripts).

The seven-marker B-like score was computed in plasma-cell pseudobulks of patients who also had at least 20 mature B cells (memory, unswitched memory and naive B cells). Similarity to the patient’s own mature B cells was the Spearman correlation across 15,302 expressed genes, excluding immunoglobulin, mitochondrial, ribosomal, D-type cyclin and the six primary genes. Both measures were compared between groups with HC3 linear models, with Benjamini–Hochberg correction across the three comparisons originally planned (the third, against tumour plasma cells, does not address similarity to normal cells and is not reported). Per-marker tests were post hoc (correction across seven markers).

Microenvironment composition was compared as the percentage of non-plasma cells for 69 cell populations, 30 aggregate populations and 12 population ratios, using rank-biserial effects, two-sided permutation tests (49,999 permutations) and Benjamini–Hochberg correction across all 111 comparisons. For visualisation, cell densities and mean normalised expression were computed on the UMAP embedding supplied with the atlas, weighting cells so that each patient contributed equally. As a descriptive check of cell identity, *CCND1* detection (at least one count) was compared between CD20-positive plasma cells, CD20-negative plasma cells and mature B cells of t(11;14) patients. These analyses were exploratory.

### Institutional cohort: feasibility of orthogonal protein-level replication

We audited the Baccelli Unit archival clinical and laboratory workbooks (Myeloma all patients data.xlsx, archived version dated 11 December 2026; coorte Bari_NDMM13_08_2020.xls; and adam17Copia di coorte Bari_NDMM28_04_2019.xls). The primary clinical worksheet was restricted to rows with both name fields present, and identity keys were normalised from surname, given name and recorded date of birth. The MM subset required at least one record labelled MM1D, RRMM or MM. Explicit mentions of 11;14 in the cytogenetic text field were screened, not interpreted as centrally adjudicated FISH calls. Historical ADAM17 plasma-cell measurements were reviewed at the record level; redundant worksheet copies were not counted twice. A genotype–protein comparison required a verified individual-level crosswalk, interpretable FISH results and source-level assay quality control. No imputation, approximate identity linkage or pooling with the transcriptomic cohorts was performed. The audit used only aggregate counts in the manuscript.

## Results

### Expression structure estimated without genotype labels

Of the 767 complete expression profiles, 511 and 256 contributed to the discovery and internal holdout sets, respectively. Clinical and molecular annotations were complete for 435 discovery cases (84 t(11;14)-positive) and 216 holdout cases (47 positive). Parallel analysis of the discovery expression matrix retained 11 components accounting for 52.7% of its total variance (Fig. 1a). The projected scores of positive and negative cases overlapped (Fig. 1b). In the holdout, five of the 11 components were associated with t(11;14) at q<0.05 in the post hoc correction across the 55 component–lesion coefficients with adequate group sizes. The largest positive coefficient was for PC7 (1.32 training SD; 95% CI, 1.07–1.57; q=6.83×10⁻²⁴); PC2 was also positively associated (0.94 SD; 95% CI, 0.68–1.19; q=1.56×10⁻¹¹). PC5, PC8 and PC10 were negatively associated under the fitted orientation. Other lesions were associated with several of the same or different components. All coefficients, including those for sparse lesions, and component loadings are provided in the accompanying tables.

**Figure 1.**
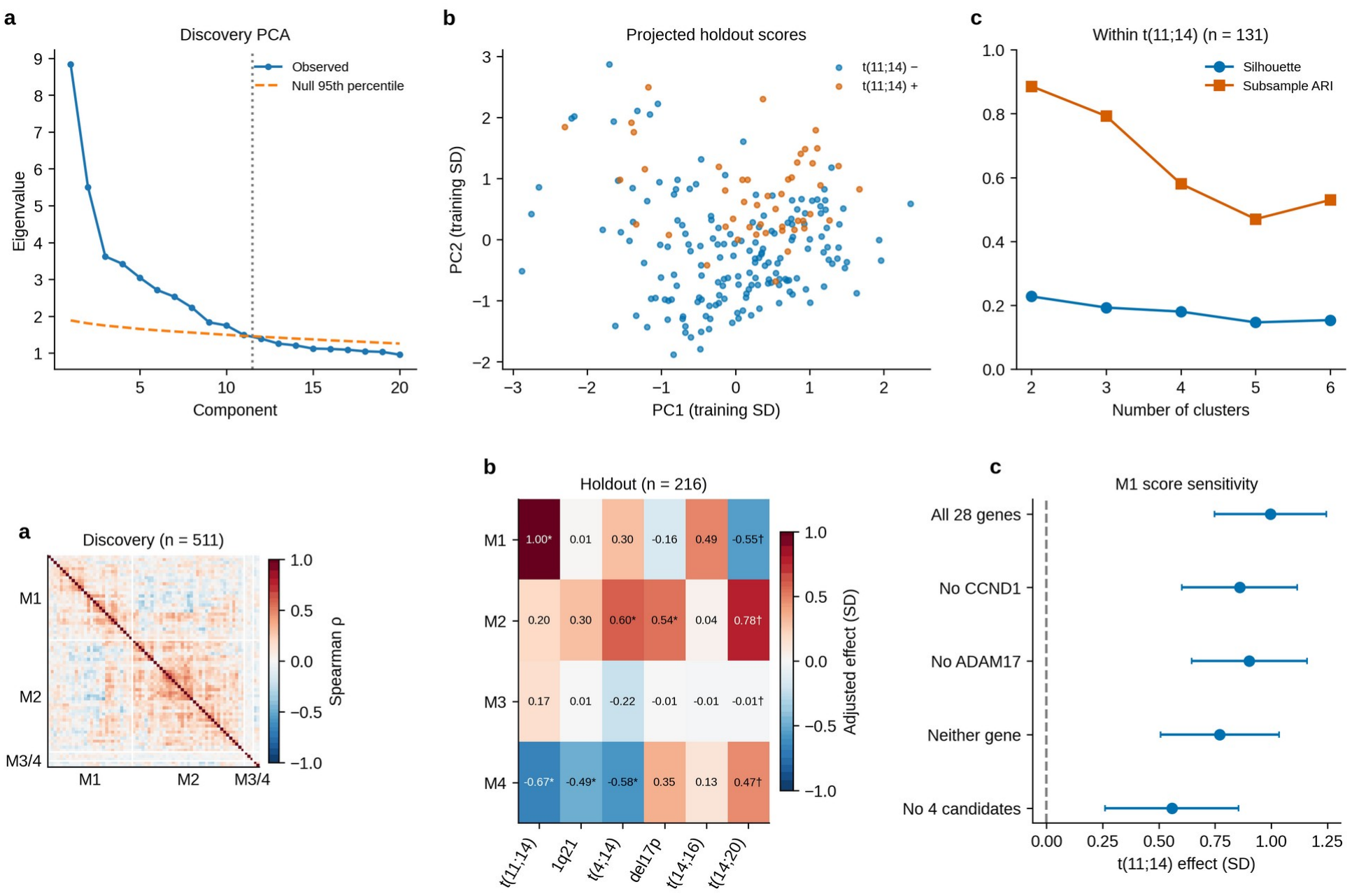
Expression structure and modules derived without genotype labels. (a) Discovery PCA eigenvalues (n=511) and the 95th percentile from 200 independently permuted expression matrices; 11 components were retained. (b) Projection of the first two fixed component scores into the 216 holdout profiles with complete covariates. Genotype was assigned after projection. (c) Silhouette coefficients and median adjusted Rand indices (ARI) across 100 subsamples for K-means partitions of the 131 t(11;14)-positive cases. Higher ARI indicates partition reproducibility, not necessarily distinct biological subtypes. (d) Spearman correlation matrix in the 511 discovery profiles, ordered by four modules selected using expression alone; M3 and M4 contain three and two genes, respectively. (e) Adjusted module–lesion coefficients in the 216 complete-covariate holdout cases (training-score SD units). Asterisks denote q<0.05 in the post hoc correction across 20 adequately represented coefficients; dagger denotes sparse t(14;20), shown descriptively only. (f) M1 association with t(11;14) after refitting the discovery score without individual candidate transcripts or combinations thereof, using fixed membership of remaining genes. Points and bars denote adjusted effects and 95% CIs. “Neither gene” denotes exclusion of both CCND1 and ADAM17; “No 4 candidates” denotes exclusion of CCND1, ADAM17, CREBBP and GABARAPL1.

Among t(11;14)-positive complete cases, eight components were retained by parallel analysis, accounting for 50.1% of expression variance. The best silhouette was obtained with two clusters (0.228; sizes 86 and 45), with a median subsample ARI of 0.886 (Fig. 1c). Excluding *CCND1* and *ADAM17* gave an ARI of 0.909 relative to the original partition; excluding these two genes together with *CREBBP* and *GABARAPL1* gave an ARI of 0.939. Rank transformation gave an ARI of 0.939. The modest silhouette indicates considerable overlap, consistent with continuous heterogeneity rather than discrete subtypes.

### Coexpression modules and their relationship with recurrent lesions

No candidate partition with three or more modules had a minimum module size of three genes. Applying the two-gene fallback yielded four modules, containing 28, 37, three and two transcripts, respectively. The discovery silhouette was 0.089 and median bootstrap ARI 0.494 (10th percentile, 0.191). The modest separation and stability do not support definitive network taxonomy. Nonetheless, the fixed expression scores provide a means of assessing whether the associations with genomic lesions extend beyond individual genes (Fig. 1d).

In the internal holdout, M1 was positively associated with t(11;14) (0.997 training SD; 95% CI, 0.748–1.246; q=8.02×10⁻¹⁴ in the post hoc correction across 20 adequately represented module–lesion coefficients). Its discovery PC1 explained 15.4% of within-module expression variance. M1 contained *ADAM17*, *CREBBP*, *GABARAPL1*, *CCND1*, *RICTOR*, *CDC42*, *RELA* and *SRC*, among other transcripts. *CREBBP* and *GABARAPL1* had the largest absolute first-component loadings (0.368 and 0.335); *ADAM17* contributed a loading of 0.248. M2 (37 genes) was associated with t(4;14) and del(17p13) in the holdout (q<0.05 for each). M3, comprising three genes, was not associated with any adequately represented lesion after correction. M4, containing *CNTN5* and *LSAMP*, was negatively associated with t(11;14) (−0.666 SD; 95% CI, −0.971 to −0.361; q=1.86×10⁻⁴), gain(1q21) and t(4;14) (Fig. 1e). Thus, M4 was not restricted to the t(11;14) subgroup. Associations involving t(14;20) were not interpreted because of the very small number of positive cases.

The M1 score remained associated with t(11;14) after excluding *CCND1* (0.859 SD; 95% CI, 0.602–1.116), *ADAM17* (0.902; 0.646–1.159), or both (0.771; 0.507–1.034). Removing *CCND1*, *ADAM17*, *CREBBP* and *GABARAPL1* together attenuated the association but did not abolish it (0.557; 0.260–0.855; q=0.000244 across the five sensitivity comparisons; Fig. 1f). The 24 remaining transcripts accounted for a first component explaining 13.1% of their discovery variance. These results indicate that the module–genotype relationship is not solely attributable to the presence of the four selected transcripts in its score. They do not establish stable module membership in another population.

### Expression differences associated with t(11;14)

Of 651 patients with complete expression and covariate data, 131 (20.1%) were t(11;14)-positive and 520 were negative (Table 1). Thirty-two of the 70 transcript-specific associations met the FDR threshold (Fig. 2). *CCND1* showed the largest positive effect (1.76 SD; 95% CI, 1.67–1.84). Among the remaining transcripts, *CREBBP* had the smallest adjusted P value (1.08 SD; 95% CI, 0.90–1.26; q=9.62×10⁻³⁰), followed by *ADAM17* (1.04 SD; 95% CI, 0.84–1.24; q=8.38×10⁻²³). *GABARAPL1* was also increased (0.74 SD; 95% CI, 0.56–0.93; q=9.02×10⁻¹⁴). Other positive associations included *PATJ* (source alias *INADL*), *SRC*, *CDC42* and *MAPK1*. *NCAM1* (CD56; −0.89 SD; 95% CI, −1.07 to −0.71; q=4.38×10⁻²¹), *CNTN5* and *PECAM1* were reduced. The results thus extended beyond *CCND1* and included transcripts related to chromatin regulation, signalling, membrane organisation and vesicular trafficking.

**Table 1.** Analytical populations and t(11;14) annotation. Values are counts of unique patients. The three external cohorts are independent of CoMMpass; in GSE222727 the groups were defined by CCND1 expression rather than by confirmed cytogenetic status. The two CoMMpass expression matrices overlap, and the IA21 comparison uses paired informative original and IA21 annotations rather than an independent cohort. Within the primary t(11;14)-positive group, 32 of 131 patients had gain(1q21). The expression-only split included 511 discovery and 256 holdout profiles before linkage to complete clinical covariates. In GSE222727, one t(11;14)-like case and 14 other cases had spiked *FGFR3* expression. Single-cell counts refer to a subset of CoMMpass patients and are not an additional independent cohort; t(11;14) is defined there by the whole-genome sequencing *CCND1* translocation call. In GSE116294, 15 plasma cell leukaemia samples were added in a sensitivity analysis. In GSE2658, 145 samples with a predominant myeloid signature were excluded from the primary analysis and retained in a sensitivity analysis.

| **Analysis** | **Total** | **t(11;14)+** | **t(11;14)−** |
|---|---|---|---|
| 70-transcript primary model | 651 | 131 | 520 |
| IA21 sensitivity | 642 | 127 | 515 |
| 19-transcript comparison | 679 | 137 | 542 |
| Original / IA21 paired calls | 885 | 175 | 710 |
| No other IGH rearrangement | 532 | 131 | 401 |
| FISH-informative expression subset | 175 | 44 | 131 |
| IA11 outcome analysis with IA21 annotation | 675 | 132 | 543 |
| Expression-only discovery (complete covariates) | 435 | 84 | 351 |
| Projected internal holdout (complete covariates) | 216 | 47 | 169 |
| External RNA cohort (GSE222727), CCND1-high proxy | 98 | 25 | 73 |
| External array cohort (GSE116294), FISH-defined | 50 | 12 | 38 |
| External array cohort (GSE2658), CD-1/CD-2 subgroups | 414 | 88 | 326 |
| CoMMpass single-cell, plasma-cell pseudobulk | 174 | 35 | 139 |
| CoMMpass single-cell, paired plasma and mature B cells | 159 | 32 | 127 |
| CoMMpass single-cell, microenvironment composition | 224 | 42 | 182 |

**Figure 2.**
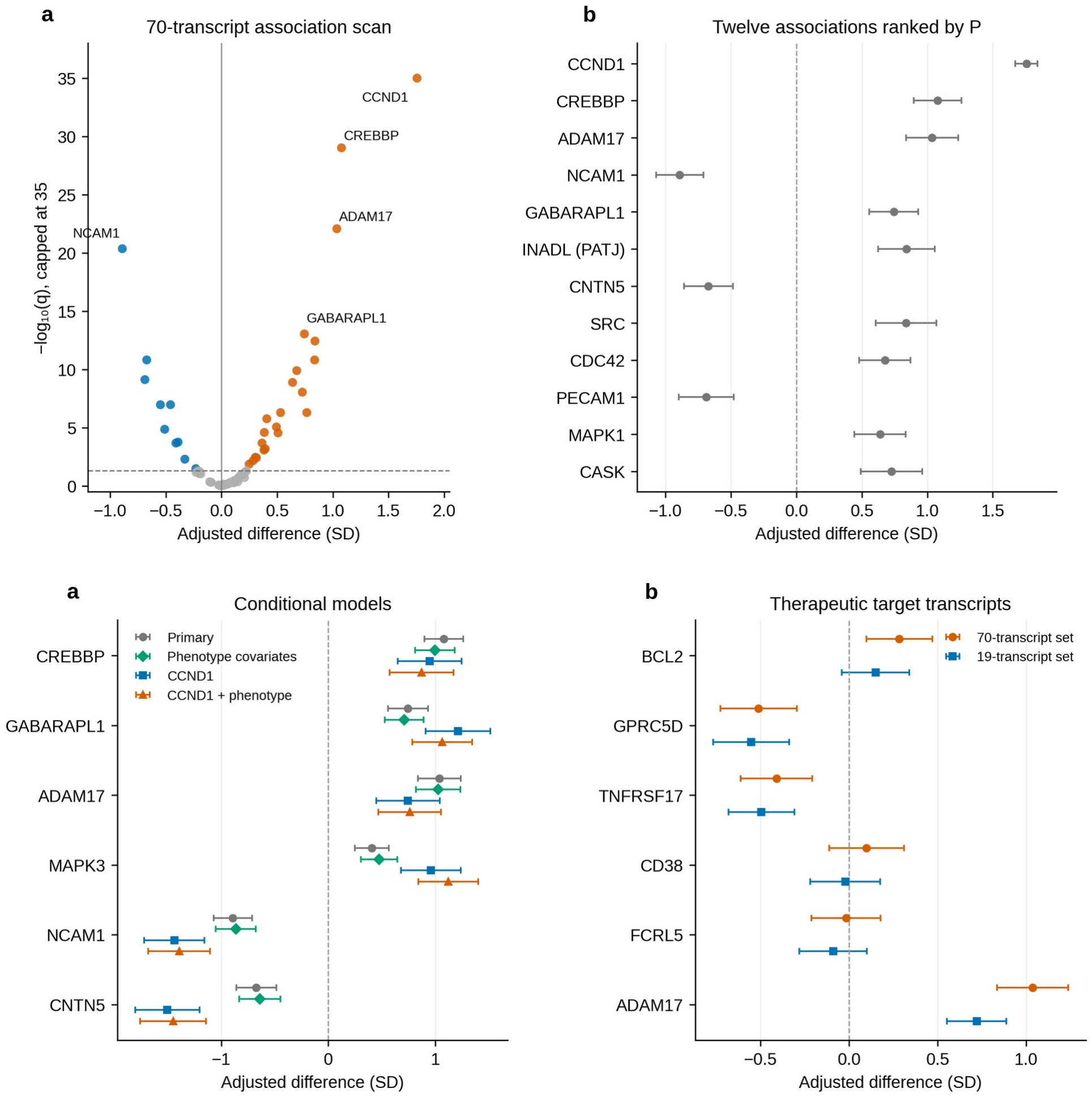
Transcript associations with t(11;14) and their conditional robustness. (a) Association scan for all 70 transcripts in 651 complete cases; adjusted differences in standardised log2(x+1) expression and Benjamini–Hochberg q values. Orange and blue indicate positive and negative associations at q<0.05, respectively; grey denotes q≥0.05. The vertical axis is capped at 35, including the CCND1 probability below numerical precision. (b) The 12 transcripts ranked by smallest nominal P value. Points indicate adjusted effects; bars, 95% CIs. All models adjust for the other five cytogenetic lesions, age, sex and ISS. (c) Selected transcript associations in the primary model and models including SDC1, PECAM1 and MKI67, CCND1, or all four expression covariates (n=651). Estimates are conditional associations, not causal effects. (d) Comparison of selected target and ADAM17 estimates in the overlapping 70-transcript (n=651) and 19-transcript (n=679) sets. Each expression matrix was standardised separately. Points and bars represent adjusted estimates and 95% CIs.

### Consistency across molecular annotation and expression transformation

Among 885 patients with informative original and IA21 annotations, all classifications agreed (175 positive and 710 negative). FISH agreed with the original annotation in 200 of 206 informative paired records (97.1%) and with IA21 in 188 of 193 paired records (97.4%). Replacing t(11;14) with the IA21 annotation yielded 642 complete cases, including 127 positives. Thirty-one of the 32 significant primary associations remained significant, and the Pearson correlation between the 70 adjusted effect estimates was 0.9995. *CREBBP* (1.09 SD), *ADAM17* (1.03 SD) and *GABARAPL1* (0.77 SD) retained similar effect sizes (Fig. S1). Inverse normal transformation retained all 32 primary associations at q<0.05, with 37 associations meeting the threshold overall. The complete agreement suggests that the original and IA21 calls may share the same underlying annotation source. The IA21 model therefore primarily assesses sensitivity to restricting the population to paired informative calls, while the rank transformation assesses sensitivity to expression scaling; neither provides independent replication.

### Conditional associations with cyclin D1 and phenotype-related transcripts

The association of *CREBBP* with t(11;14) persisted after including *SDC1*, *PECAM1* and *MKI67* as covariates (0.99 SD; 95% CI, 0.81–1.18). With additional conditioning on *CCND1*, *CREBBP* remained increased (0.87 SD; 95% CI, 0.57–1.17; q=1.17×10⁻⁷), as did *ADAM17* (0.76 SD; 95% CI, 0.47–1.05; q=2.56×10⁻⁶). *GABARAPL1* and *MAPK3* showed larger conditional estimates than in the primary model (1.06 SD; 95% CI, 0.79–1.34; q=1.41×10⁻¹², and 1.12 SD; 95% CI, 0.84–1.40; q=1.04×10⁻¹³, respectively). *NCAM1* and *CNTN5* remained reduced (Fig. 2c). Larger conditional estimates should be interpreted in light of the strong association of *CCND1* with the translocation and correlations among expression covariates.

### Therapeutic target transcripts and *BCL2* expression

*GPRC5D* and *TNFRSF17* (BCMA) were less expressed in t(11;14) cases (−0.51 SD; 95% CI, −0.73 to −0.29; q=1.38×10⁻⁵, and −0.41 SD; 95% CI, −0.61 to −0.21; q=2.09×10⁻⁴, respectively). *BCL2* was increased in the 70-transcript matrix (0.28 SD; 95% CI, 0.10–0.47; q=0.0068), whereas *CD38* and *FCRL5* did not differ significantly in the primary model. In the overlapping 19-transcript matrix, the direction of the *ADAM17*, *NCAM1*, *PECAM1*, *GPRC5D* and *TNFRSF17* associations was consistent. *BCL2* was not significantly increased in this matrix (0.15 SD; 95% CI, −0.04 to 0.34; q=0.198), and its association was also attenuated in the fully conditional 70-transcript model (q=0.421). Thus, the *BCL2* expression result was less stable than the *ADAM17* and target-transcript differences (Fig. 2d).

### Co-occurring gain(1q21) and *BCL2*-associated expression

Among the 131 t(11;14)-positive patients, 32 had gain(1q21) and 99 did not. Only *CDH1* (E-cadherin) was associated with gain(1q21) after adjustment for multiple comparisons (−0.46 SD; 95% CI, −0.72 to −0.20; q=0.036). The association remained in the IA21-defined subset (−0.48 SD; 95% CI, −0.75 to −0.21; q=0.039). No t(11;14)-by-gain(1q21) interaction met the FDR threshold across the 70 transcripts. The within-group *CDH1* finding therefore does not establish a genotype-specific interaction (Fig. S2a).

Within t(11;14) cases, 21 of 69 residual correlations with *BCL2* were significant at q<0.05. The largest positive correlations included *MAPK1* (ρ=0.44; q=7.64×10⁻⁶), *TP53* (ρ=0.36; q=0.00065), *CSK* (ρ=0.35; q=0.00073), *LLGL1* (ρ=0.35; q=0.00073) and *MAPK3* (ρ=0.32; q=0.0027; Fig. S2b). None of the 69 *BCL2*-by-t(11;14) interaction terms reached the FDR threshold.

### Sensitivity to comparison group, missingness and the choice of multiplicity family

Of 863 patients with complete clinical and cytogenetic covariates, 651 contributed the complete 70-transcript profile and 212 did not. The proportion with t(11;14) was 20.1% versus 19.3% (SMD, 0.020). All absolute SMDs were below 0.045, and no comparison reached the FDR threshold. Gene-specific available-case models yielded the same 651 observations for every transcript. Thus, the requirement for a complete transcript panel did not exclude additional patients who had measurements for only one of the eligible genes within the complete-covariate clinical population. Missingness outside this population and unmeasured differences remain unresolved.

After excluding the other three *IGH* rearrangements, 532 cases remained, including all 131 t(11;14)-positive patients. Effect estimates for *CREBBP* (1.08 SD; 95% CI, 0.90–1.26), *ADAM17* (1.04 SD; 95% CI, 0.84–1.24), *GABARAPL1* (0.74 SD; 95% CI, 0.56–0.93) and *NCAM1* (−0.89 SD; 95% CI, −1.07 to −0.71) were essentially unchanged (Fig. S3a). This is consistent with the adjustment for the other *IGH* rearrangements in the primary model; the restricted analysis adds limited independent evidence. In the FISH-defined expression subset (44 positive and 131 negative), rank-biserial effects were 0.59 for *CREBBP*, 0.48 for *ADAM17* and 0.48 for *GABARAPL1* (q=2.22×10⁻⁷, 2.93×10⁻⁵ and 2.93×10⁻⁵, respectively; Fig. S3b). The direction of the *NCAM1* difference was also maintained (rank-biserial effect, −0.46). The FISH comparisons are unadjusted and concern an overlapping patient subset.

All 32 primary t(11;14) associations remained significant when correction was applied across the 420 gene–cytogenetic coefficients rather than the 70 t(11;14)-specific tests. The corresponding q values for *CREBBP*, *ADAM17* and *GABARAPL1* were 2.89×10⁻²⁹, 1.88×10⁻²² and 1.80×10⁻¹³. The contrasts against other *IGH*-associated coefficients, however, revealed that not every increased transcript was specific to t(11;14). *ADAM17* showed larger adjusted coefficients for t(11;14) than for t(4;14), t(14;16) and t(14;20) (all contrast q<0.05). *CREBBP* differed from t(14;16) (q=0.00059), but the contrasts against t(4;14) and t(14;20) did not meet the 5% FDR threshold. *GABARAPL1* differed from t(14;20) (q=0.0056) but not t(4;14) or t(14;16). The findings suggest a shared component of chromatin- and vesicle-associated expression across genetic backgrounds, with differences in the magnitude of individual coefficients. The rare MAF-family groups limit the precision of these comparisons.

Bootstrap estimates for the four selected genes were positive in all 1,000 resamples. The percentile intervals were 0.89–1.24 for *CREBBP*, 0.56–0.93 for *GABARAPL1*, 0.84–1.24 for *ADAM17* and 0.26–0.56 for *MAPK3*. These intervals describe internal resampling stability after candidate selection; they do not correct selection bias, exclude all influential observations or provide external validation.

### Concurrent abundance of *CREBBP*, *GABARAPL1* and *ADAM17*

The three pairwise upper-quartile expression variables were more frequently observed in t(11;14) cases. For *CREBBP* and *ADAM17*, the corresponding counts were 55/131 versus 29/520 (adjusted OR, 17.27; 95% CI, 9.34–31.95). For *CREBBP* and *GABARAPL1*, they were 43/131 versus 27/520 (OR, 14.79; 95% CI, 7.43–29.43), and for *GABARAPL1* and *ADAM17*, 42/131 versus 22/520 (OR, 12.03; 95% CI, 6.17–23.46). All three transcripts were in their respective upper quartiles in 35/131 (26.7%) t(11;14)-positive patients and 8/520 (1.5%) negative patients (adjusted OR, 27.84; 95% CI, 10.44–74.27; q=3.03×10⁻¹¹; Fig. 3a). The wide interval for the triple-expression comparison reflects the limited number of negative-genotype patients meeting all three thresholds; the magnitude of the adjusted OR should therefore be interpreted cautiously. The increases in the three transcripts therefore occurred in the same patients, although coexpression in individual cells cannot be inferred.

**Figure 3.**
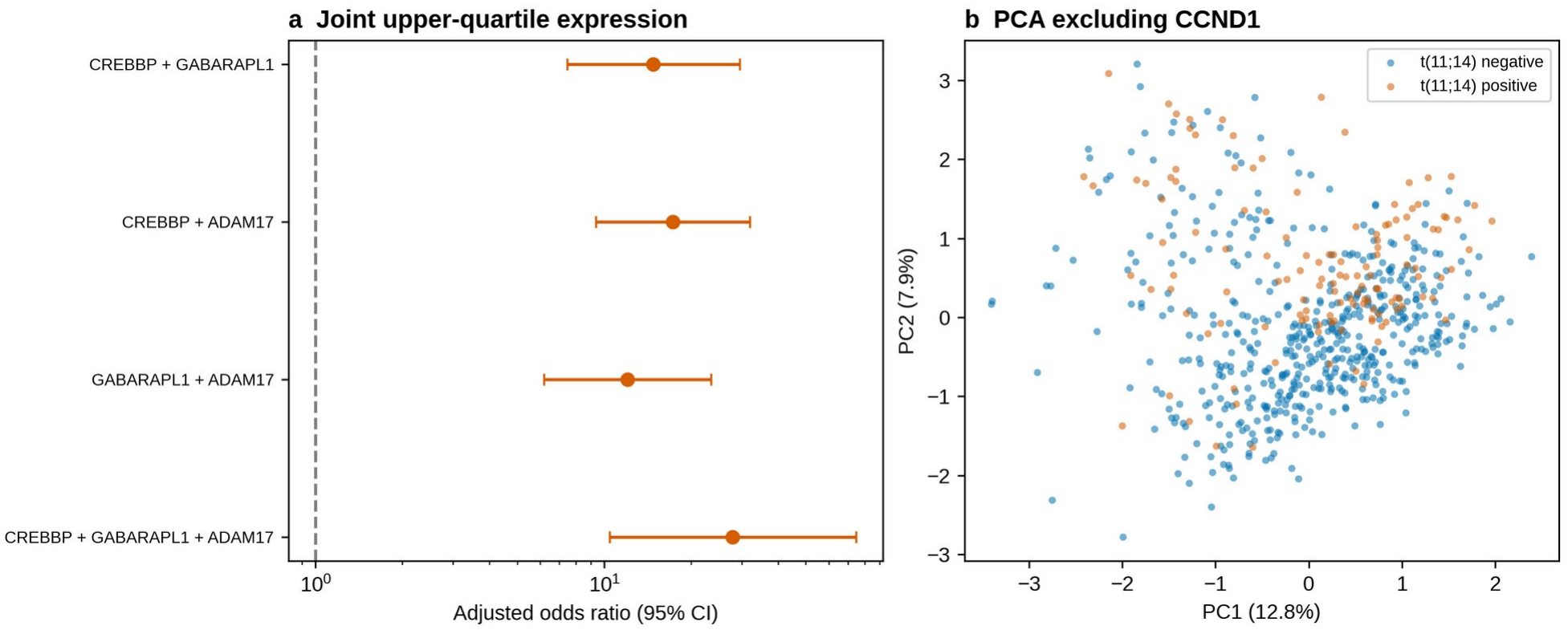
Concurrent transcript abundance and expression variation excluding CCND1. (a) Adjusted odds ratios and 95% CIs for joint upper-quartile expression of candidate pairs and the three transcripts together (n=651). Thresholds were based on the 767 complete expression profiles. (b) First two standardised PCA scores for the 69-transcript set excluding CCND1 in the 651 complete cases; percentages denote explained variance. Scores overlap between genotypes. The complete set of five component associations and loadings is supplied.

In the positive genotype, 78, 57 and 74 patients had upper-quartile *CREBBP*, *GABARAPL1* and *ADAM17* values, respectively. The observed triple-high count (35) exceeded the count expected under mutual independence (19.17; permutation q=0.00020). In the negative genotype the corresponding observed and expected counts were 8 and 3.09 (q=0.011). Thus, deviations from the independence of marginal high-expression indicators occurred in both genotypes. We therefore tested genotype-associated differences in continuous slopes.

### Genotype-associated expression variation after exclusion of *CCND1*

The first five components of the PCA performed after excluding *CCND1* accounted for 35.3% of the variation across the remaining 69 transcripts. The first and second components accounted for 12.8% and 7.9%, respectively. After covariate adjustment, the second component showed the largest association with t(11;14) (0.93 SD; 95% CI, 0.74–1.11; q=1.38×10⁻²²), with significant associations also observed for components 1, 3 and 4. The first two component scores overlapped substantially between genotypes (Fig. 3b).

Because *CCND1* was removed before the PCA, these component associations indicate that the relationship between t(11;14) and the broader expression panel was not simply a consequence of the *CCND1* measurement.

### Genotype-dependent association between *GABARAPL1* and *ADAM17* in CoMMpass

In patients with t(11;14), residual correlations between *CREBBP* and *ADAM17* (ρ=0.47), *CREBBP* and *GABARAPL1* (ρ=0.34), and *GABARAPL1* and *ADAM17* (ρ=0.32) were positive after adjustment for the other covariates (all q<0.001). In negative patients, correlations involving *CREBBP* remained positive, whereas the residual correlation between *GABARAPL1* and *ADAM17* was −0.07 (q=0.110). In a common regression model containing a *GABARAPL1*-by-t(11;14) interaction, the adjusted slope relating *ADAM17* to *GABARAPL1* was −0.10 in negative cases and 0.32 in positive cases. The estimated slope difference was 0.42 SD (95% CI, 0.20–0.64; nominal P=1.85×10⁻⁴; q=0.00056 across the three candidate-pair tests). The interaction terms for the other two candidate pairs did not reach q<0.05 in that family.

In the extended analysis of all 4,830 directed transcript-pair interactions, 173 coefficients met the 5% FDR threshold. The *GABARAPL1*–*ADAM17* interaction remained significant (q=0.0112); the reverse orientation also met the threshold (difference, 0.36 SD; 95% CI, 0.20–0.53; q=0.00255). Strong associations were also observed for other pairs, including several involving *CCND1*, whose interpretation is complicated by the marked shift in *CCND1* abundance across genotypes; the full scan is provided.

The full directed screen also identified genotype-associated changes involving *ADAM17* and *TP53*, *SRC*, *TJP2*, *ARID5A* and *RICTOR*. For example, models with *ADAM17* as predictor and *TP53* or *SRC* as outcome gave global q values of 4.48×10⁻⁶ and 3.88×10⁻⁵, respectively, smaller than those of either *GABARAPL1*–*ADAM17* orientation. *GABARAPL1* is therefore not a unique *ADAM17*-associated transcript; the pair was followed in more detail because of the joint expression findings and its membership of M1.

The *GABARAPL1*-by-t(11;14) slope difference persisted in the IA21 sensitivity population (0.43 SD; 95% CI, 0.20–0.65), after rank transformation (0.43; 0.20–0.66), in the subset without other *IGH* translocations (0.41; 0.18–0.64) and after conditioning on *CCND1*, *SDC1*, *PECAM1* and *MKI67* (0.41; 0.19–0.63). Restriction to the overlapping central expression range of *GABARAPL1* retained 455 patients, including 104 positive patients, and yielded a larger slope difference (0.77; 0.33–1.20). Inclusion of a common quadratic predictor term did not remove the interaction (0.43; 0.20–0.65). The adjusted relationships and sensitivity estimates are shown in Supplementary Fig. S4. This interaction replicated with FISH-defined genotype in GSE116294 but not in the Ramberger cohort or GSE2658 (below).

### External gene-level replication

In the external RNA-sequencing cohort, *CCND1* expression was bimodal. The high-expression component (mean log2(TPM+1), 7.89 versus 1.96) contained 25 of 98 newly diagnosed patients (25.5%), and the components did not overlap (lowest value in the high component, 5.92; highest value in the low component, 5.43). These t(11;14)-like cases had lower *CCND2* (median log2(TPM+1), 0.48 versus 2.17) and higher *MS4A1* (1.55 versus 0.77) expression, as expected for t(11;14) disease, and only one showed spiked *FGFR3* expression (Table 1).

Four of the six primary gene-level associations showed concordant differences in the *CCND1*-high comparison at q<0.05 (Fig. 4c,d; Additional file 1): *ADAM17* (0.60 SD; 95% CI, 0.21–0.98; q=0.012), *GABARAPL1* (0.51 SD; 95% CI, 0.08–0.94; q=0.032), *NCAM1* (−0.67 SD; 95% CI, −1.14 to −0.20; q=0.012) and *GPRC5D* (−0.69 SD; 95% CI, −1.15 to −0.22; q=0.012). *CREBBP* was increased in the same direction without reaching significance (0.29 SD; 95% CI, −0.12 to 0.70; q=0.19), and *TNFRSF17* showed no statistically significant difference (0.03 SD; 95% CI, −0.44 to 0.50; q=0.90); this interval does not establish equivalence. Across the seven transcripts with quantitative CoMMpass estimates, the descriptive Pearson correlation between adjusted CoMMpass and unadjusted external estimates was 0.85. Qualitative codes for the remaining nine transcripts were not included. Among secondary transcripts, *BCL2* (0.59 SD; 95% CI, 0.18–1.00), *SRC* (0.97 SD; 95% CI, 0.39–1.54) and *PATJ* (0.64 SD; 95% CI, 0.19–1.08) were increased (each q=0.017 across 16 transcripts), whereas *MAPK3*, *MAPK1*, *CDC42*, *PECAM1* and *CNTN5* did not reach statistical significance. Removing *FGFR3*-spiked cases from the comparison group (n=59) gave similar estimates for *ADAM17* (0.60 SD; 95% CI, 0.19–1.00), *GABARAPL1* (0.60 SD; 95% CI, 0.15–1.05), *GPRC5D* (−0.54 SD; 95% CI, −1.01 to −0.07) and *NCAM1* (−0.55 SD; 95% CI, −1.04 to −0.07).

**Figure 4.**
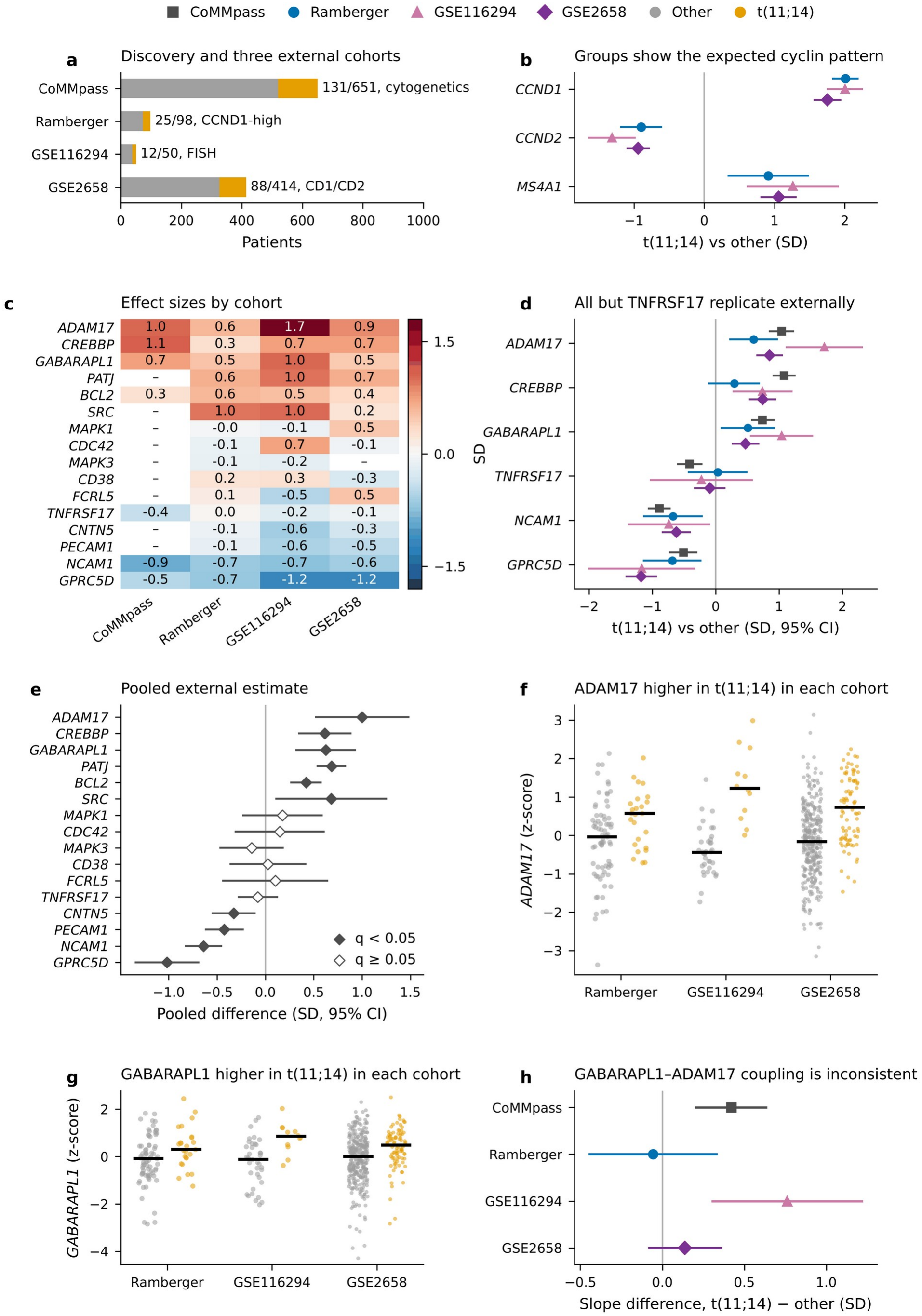
Replication in three independent cohorts. (a) Cohorts and group sizes; t(11;14) defined by cytogenetics (CoMMpass), high CCND1 expression (Ramberger et al., GSE222727), FISH (GSE116294) or CD-1/CD-2 molecular subgroups (GSE2658, myeloid-signature samples excluded). (b) CCND1, CCND2 and MS4A1 differences confirming the expected group features. (c) Differences for the 16 transcripts named in the CoMMpass results (SD units); CoMMpass values are covariate-adjusted estimates (n=651), external values are unadjusted Welch estimates; dashes indicate no quantitative CoMMpass estimate. (d) The six primary associations with 95% CIs in the four cohorts. (e) DerSimonian–Laird random-effects estimates pooled across the three external cohorts; filled markers, q<0.05 across 16 transcripts. (f, g) Standardised ADAM17 and GABARAPL1 expression by group; bars, medians. (h) Difference in the ADAM17-on-GABARAPL1 slope between t(11;14) and other cases (ordinary least squares with HC3 95% CIs).

By contrast, the CoMMpass genotype-dependent *GABARAPL1*–*ADAM17* relationship did not replicate. *ADAM17* and *GABARAPL1* were positively correlated in both groups (Spearman ρ=0.60 in each), and the slope difference was −0.06 SD (95% CI, −0.45 to 0.34; P=0.78; Fig. 4h).

### Replication with cytogenetic and molecular-subgroup annotation

In both annotated cohorts, the t(11;14) groups showed the expected increase in *CCND1* and decrease in *CCND2* expression (Fig. 4b). With FISH-defined t(11;14) (GSE116294; 12 versus 38 patients), all five non-BCMA primary associations replicated: *ADAM17* (1.72 SD; 95% CI, 1.11–2.33), *GABARAPL1* (1.04 SD; 95% CI, 0.54–1.54), *CREBBP* (0.74 SD; 95% CI, 0.27–1.21), *NCAM1* (−0.74 SD; 95% CI, −1.39 to −0.08) and *GPRC5D* (−1.17 SD; 95% CI, −2.01 to −0.32; all q≤0.035), whereas *TNFRSF17* did not differ (−0.22 SD; 95% CI, −1.04 to 0.59). In GSE2658 (88 CD-1/CD-2 versus 326 other patients), the same five associations replicated (for example, *ADAM17*, 0.85 SD; 95% CI, 0.64–1.06; *GPRC5D*, −1.17 SD; 95% CI, −1.42 to −0.93; all q<0.001), and *TNFRSF17* again did not differ (−0.09 SD; 95% CI, −0.34 to 0.16) (Fig. 4c,d,f,g; Fig. 6b; Additional file 2).

Pooled across the three external cohorts, *ADAM17* (1.00 SD; 95% CI, 0.51–1.49), *CREBBP* (0.62 SD; 95% CI, 0.34–0.89), *GABARAPL1* (0.62 SD; 95% CI, 0.31–0.94), *NCAM1* (−0.64 SD; 95% CI, −0.83 to −0.45) and *GPRC5D* (−1.02 SD; 95% CI, −1.35 to −0.68) differed by genotype, whereas *TNFRSF17* did not (−0.08 SD; 95% CI, −0.29 to 0.13) (Fig. 4e). Heterogeneity was substantial for *ADAM17* (I²=82%), reflecting a larger effect with FISH-defined genotype, and absent for *NCAM1* (I²=0%). Among secondary transcripts, *BCL2* (0.42 SD; 95% CI, 0.26–0.59), *PATJ* (0.68 SD; 95% CI, 0.53–0.84), *SRC*, *PECAM1* and *CNTN5* differed in the pooled analysis. Estimates were similar when plasma cell leukaemia was added to GSE116294, when the myeloid-signature samples were retained in GSE2658 and for CD-2 alone; with CD-1 alone (28 patients), *GABARAPL1* was not increased (0.05 SD) (Additional file 2). The genotype-dependent *GABARAPL1*–*ADAM17* slope replicated in GSE116294 (0.76 SD; 95% CI, 0.30–1.22) but not in GSE2658 (0.14 SD; 95% CI, −0.09 to 0.36) or the Ramberger cohort (Fig. 4h).

### Differentiation state, genome-wide context and therapeutic antigens

t(11;14) cases had higher B-like scores in all three external cohorts (Fig. 5a). After adjustment for the score, increased *ADAM17* persisted in GSE116294 (1.56 SD; 95% CI, 0.67–2.44) and GSE2658 (0.71 SD; 95% CI, 0.47–0.95) but not in the Ramberger cohort (0.13 SD; 95% CI, −0.25 to 0.50). *NCAM1* estimates were essentially unchanged in magnitude, and decreased *GPRC5D* persisted in GSE2658 (−0.99 SD; 95% CI, −1.26 to −0.73) and the Ramberger cohort (−0.95 SD; 95% CI, −1.47 to −0.44) but was attenuated in GSE116294 (−0.49 SD; 95% CI, −1.27 to 0.28) (Fig. 5b,c; Fig. 6d).

**Figure 5.**
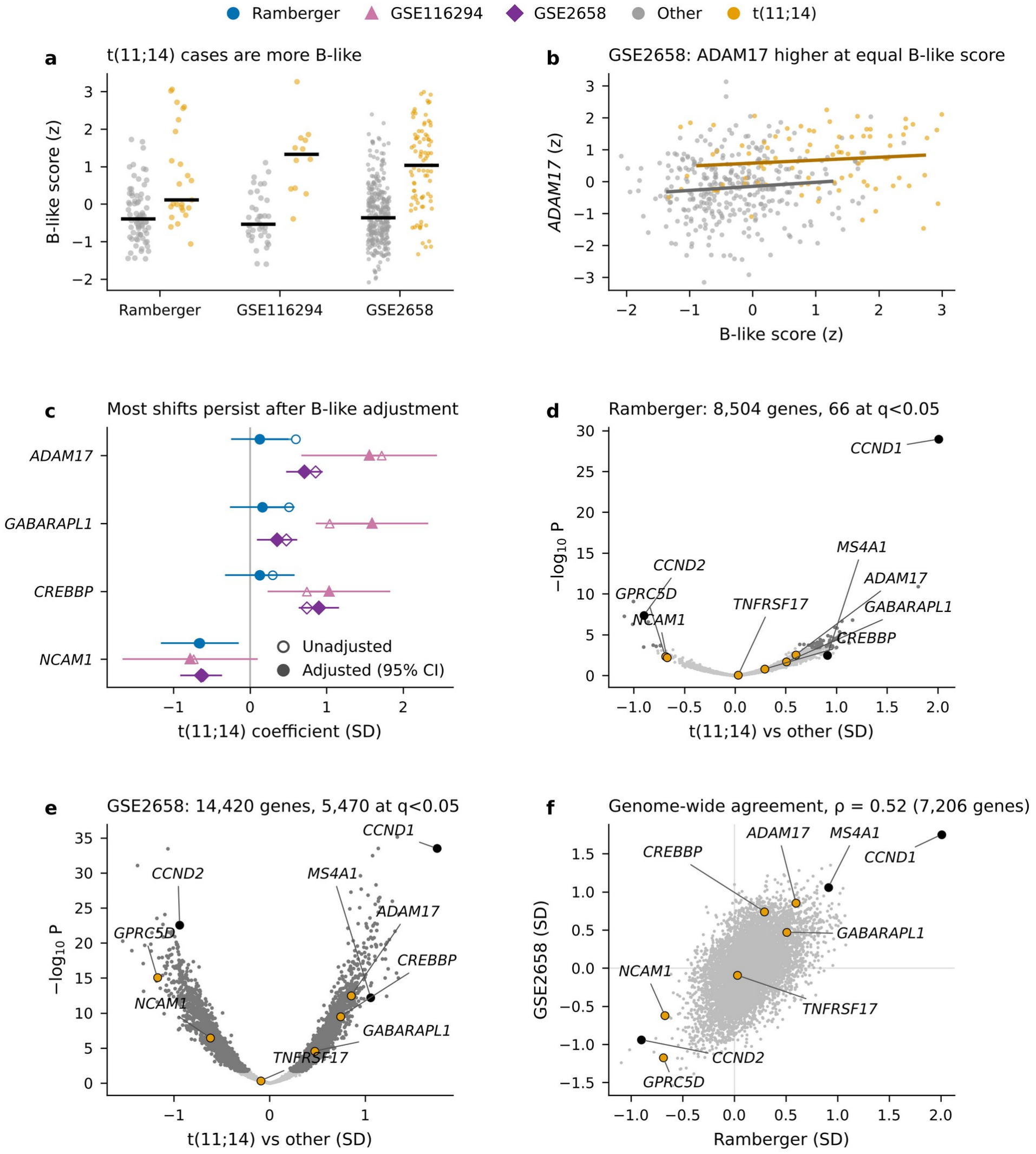
Differentiation state and genome-wide context in the external cohorts. (a) B-like score (mean standardised expression of MS4A1, CD79A, CD79B, CD19, PAX5, VPREB3 and CD22) by group; bars, medians. (b) ADAM17 against the B-like score in GSE2658, with per-group least-squares lines. (c) t(11;14) coefficients for ADAM17, GABARAPL1, CREBBP and NCAM1 without (open markers) and with (filled markers, 95% CI) adjustment for the B-like score. (d, e) Genome-wide differences in the Ramberger cohort (8,504 genes) and GSE2658 (14,420 genes); dark points, q<0.05. (f) Concordance of gene-wise effects between the two cohorts (7,206 genes).

**Figure 6.**
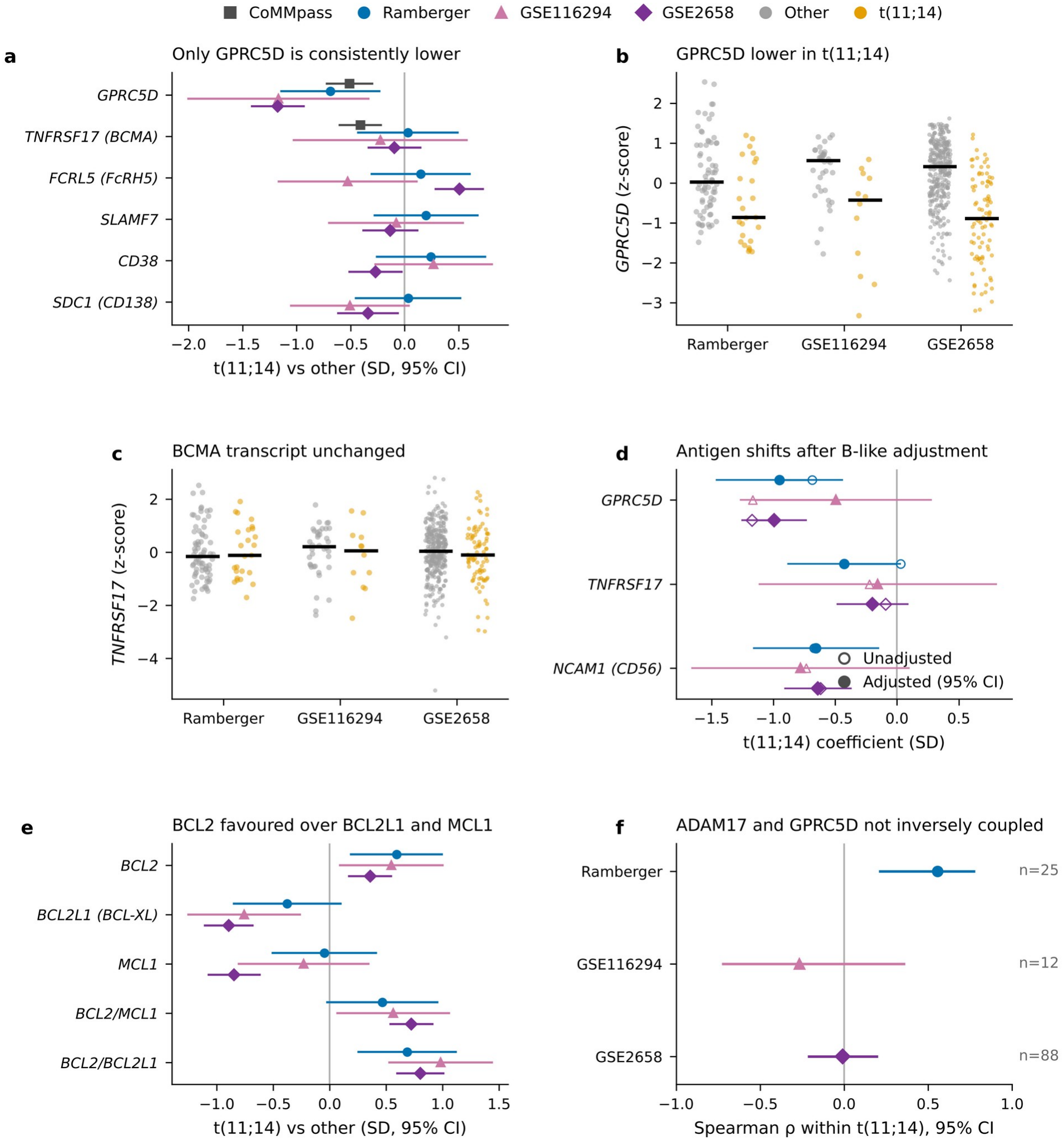
Therapeutic targets and BCL2-family balance. (a) Differences for therapeutic-antigen transcripts in the four cohorts (CoMMpass: adjusted estimates where available). (b, c) Standardised GPRC5D and TNFRSF17 (BCMA) expression by group in the external cohorts; bars, medians. (d) t(11;14) coefficients for GPRC5D, TNFRSF17 and NCAM1 (CD56) without (open markers) and with (filled markers, 95% CI) adjustment for the B-like score. (e) BCL2, BCL2L1 and MCL1 and the log2 ratios BCL2/MCL1 and BCL2/BCL2L1. (f) Spearman correlation between ADAM17 and GPRC5D within t(11;14) cases, with Fisher-z 95% CIs.

Genome-wide, 66 of 8,504 expressed genes in the Ramberger cohort and 5,470 of 14,420 in GSE2658 differed at q<0.05, with moderate concordance of gene-wise effects between the two cohorts (Spearman ρ=0.52 across 7,206 genes; Fig. 5d–f). *ADAM17* ranked 205th and 186th among genes increased in t(11;14), and *GPRC5D* 22nd and 63rd among genes decreased, in the two cohorts.

### Therapeutic targets and BCL2-family balance

Among therapeutic-antigen transcripts, only *GPRC5D* was lower in all four cohorts; the CoMMpass reduction in *TNFRSF17* was not reproduced externally, and *FCRL5*, *SLAMF7* and *CD38* showed no consistent difference (Fig. 6a–c). The ratio of *BCL2* to *BCL2L1* expression was higher in t(11;14) cases in all three external cohorts (0.69, 0.98 and 0.80 SD in the Ramberger, GSE116294 and GSE2658 cohorts), and that of *BCL2* to *MCL1* in GSE116294 and GSE2658 (0.56 and 0.72 SD; Ramberger cohort, 0.47 SD; 95% CI, −0.03 to 0.96) (Fig. 6e; Additional file 2). Within t(11;14) cases, *ADAM17* and *GPRC5D* were not inversely correlated (Spearman ρ, 0.55, −0.27 and −0.01 in the Ramberger, GSE116294 and GSE2658 cohorts; Fig. 6f).

### Single-cell data identify plasma cells as the source of the t(11;14)-associated differences

We next asked whether the differences measured in bulk samples originate in plasma cells or in contaminating cells. We first repeated the comparison in single-cell pseudobulks containing only plasma cells, available for 174 patients with a qualified genotype call (35 t(11;14) and 139 other). The bulk findings were confirmed: all six primary transcripts differed in the same direction as in the bulk CoMMpass analysis (Fig. 7a; Table 1). *ADAM17* (log2 fold change, 0.57; 95% CI, 0.34–0.79; q=8.8×10⁻⁶), *GABARAPL1* (0.66; 0.30–1.03; q=6.2×10⁻⁴) and *CREBBP* (0.41; 0.19–0.63; q=6.2×10⁻⁴) were increased, and *NCAM1* (−2.38; −3.41 to −1.35; q=2.9×10⁻⁵), *GPRC5D* (−1.15; −1.84 to −0.46; q=0.0014) and *TNFRSF17* (−0.51; −0.91 to −0.11; q=0.013) were reduced. The *TNFRSF17* difference was significant in the primary six-gene family (q=0.013) but not in the secondary 30-test family (q=0.076), and we therefore do not regard it as robust.

**Figure 7.**
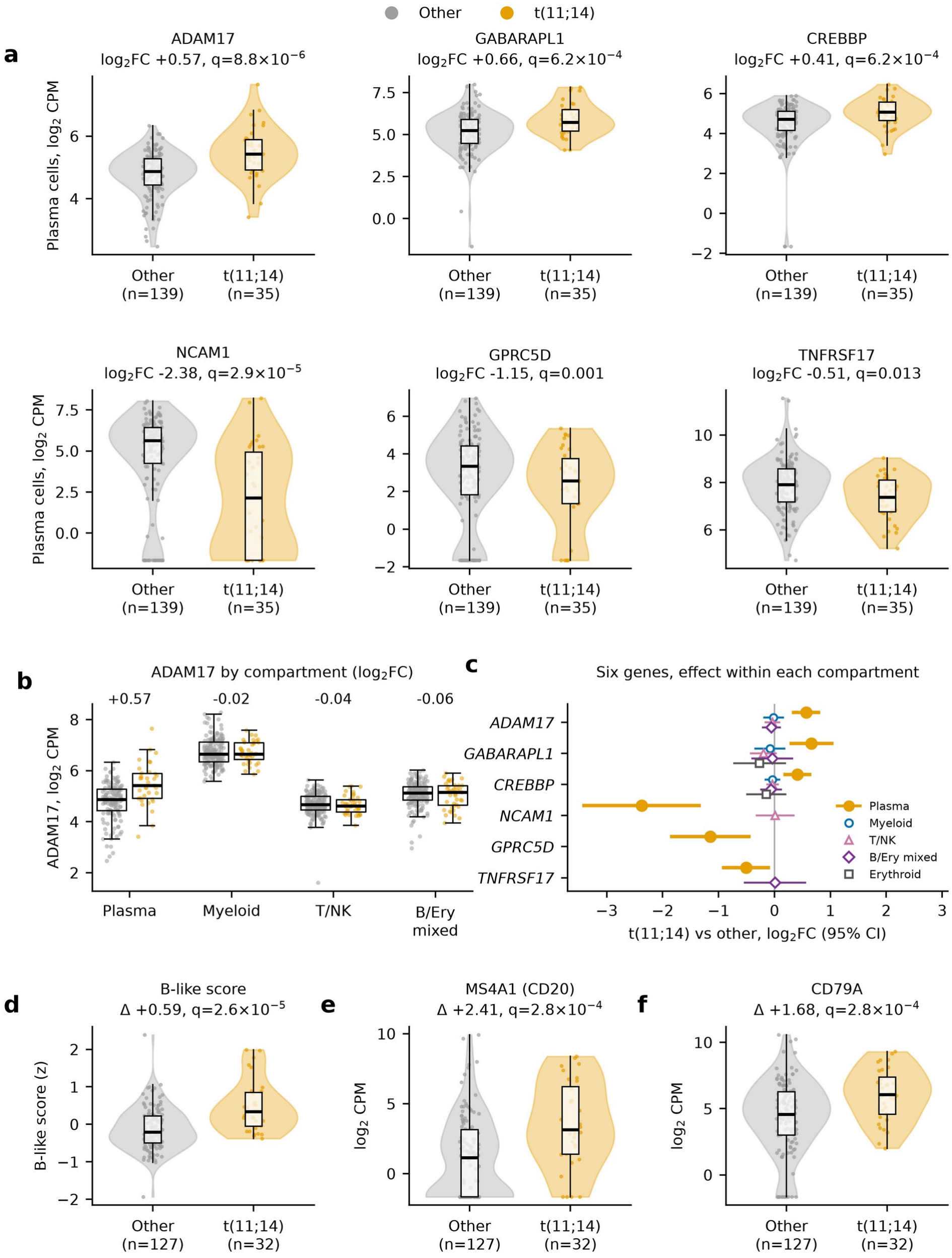
Single-cell analysis of the CoMMpass cohort. (a) The six primary transcripts in plasma-cell pseudobulks (139 other, 35 t(11;14) patients); TMM log2 counts per million (CPM); fold changes and q values from limma-voom on counts, corrected across six genes. (b) *ADAM17* by compartment and genotype; values above each pair are within-compartment log2 fold changes; only the plasma-cell difference was significant. (c) Genotype effect on each of the six transcripts estimated separately within each compartment (log2 fold change, 95% CI); combinations excluded by the expression filter are not shown. (d) Seven-marker B-like score, (e) *MS4A1* (CD20) and (f) *CD79A* in plasma cells of the patients with paired mature B cells (127 other, 32 t(11;14)); Δ, difference in means; q values corrected across three comparisons (d) or seven markers (e,f). Each point is a patient; violins show the distribution, boxes the median and interquartile range, and whiskers 1.5 times the interquartile range.

We then examined the same six transcripts in every other compartment. Several were not restricted to plasma cells: *ADAM17*, *GABARAPL1* and *CREBBP* were expressed throughout the bone marrow, and *ADAM17* was most abundant in myeloid cells (Fig. 7b; Supplementary Fig. 5a,b). Expression in a compartment did not, however, imply a genotype effect. *ADAM17* was unchanged in t(11;14) within the myeloid (log2 fold change, −0.02), T/NK (−0.04) and mixed B/erythroid (−0.06) compartments, and none of the 13 testable gene–compartment combinations outside plasma cells differed by genotype (log2 fold changes, −0.27 to 0.01; all P≥0.086; Fig. 7c; Supplementary Fig. 5c), although the myeloid, T/NK and mixed B/erythroid comparisons included more patients than the plasma-cell comparison. *NCAM1*, for example, was also expressed in T/NK cells but was reduced only in plasma cells. The remaining combinations, including all those for *GPRC5D*, were not testable because expression outside plasma cells was too low.

Paired within-patient contrasts tested this directly. The genotype effect on *ADAM17* was larger in plasma cells than in the same patients’ myeloid cells (difference, 0.75; 95% CI, 0.43–1.06), T/NK cells (0.79; 0.46–1.13) and mixed B/erythroid cells (0.80; 0.49–1.11; all q≤6.1×10⁻⁶); the comparison with the small erythroid compartment was imprecise (1.07; −0.08 to 2.22; q=0.087). The corresponding contrasts for *GABARAPL1*, *CREBBP* and *NCAM1* were significant against all four compartments. For *GPRC5D* and *TNFRSF17* the contrasts could be estimated but none was significant after correction (Supplementary Fig. 5d), so plasma-cell specificity of their reduction is not established. This is not evidence that specificity is absent. *GPRC5D* counts outside plasma cells were almost entirely zero (in myeloid cells, non-zero in 10 of 138 other and none of 35 t(11;14) patients), so its contrasts had little power by construction, and the *TNFRSF17* estimates were imprecise (versus mixed B/erythroid cells, −0.32; −0.90 to 0.26). t(11;14) plasma cells also expressed more B-cell genes. Among 159 patients with both plasma and mature B cells (32 t(11;14) and 127 other), the B-like score was higher in t(11;14) plasma cells (difference, 0.59 SD units of the standardised marker scale; 95% CI, 0.33–0.85; q=2.6×10⁻⁵; Fig. 7d), with increased *MS4A1*, encoding CD20 (difference in log2 CPM, 2.41; 95% CI, 1.21–3.61; q=2.8×10⁻⁴; Fig. 7e), *CD79A* (1.68; 0.82–2.54; q=2.8×10⁻⁴; Fig. 7f), *CD79B*, *PAX5* and *VPREB3*; *CD19* and *CD22* did not differ (Supplementary Fig. 6a,c,d). The increase in *MS4A1* matches the known association between CD20 expression and t(11;14).^17^ Transcriptome-wide similarity to the patient’s own mature B cells was also greater (difference in Spearman correlation, 0.031; 95% CI, 0.009–0.053; q=0.0079; Supplementary Fig. 6b). The score and similarity differences persisted after adjustment for cell numbers, library size and mature B-cell subset composition. Mature B cells were not more abundant in the marrow of t(11;14) patients (median 4.6% versus 4.9% of non-plasma cells; P=0.26; Additional file 4), so greater exposure to B-cell contamination in this group is not a plausible explanation. *CCND1* provided a direct check: in t(11;14) patients, *CCND1* was detected in a median of 100% of CD20-positive plasma cells (19 patients with at least five such cells) but in only 3.9% of mature B cells (32 patients), identifying the CD20-positive cells as t(11;14) plasma cells rather than misassigned B cells (Supplementary Fig. 7f). Expression maps of *ADAM17*, *CCND1* and the B-cell genes with and without t(11;14) are shown in Supplementary Fig. 7a–e.

Finally, we compared the immune microenvironment by genotype as an exploratory analysis (224 patients; 42 t(11;14)). The trend was towards a more naive T-cell compartment in t(11;14) patients, with higher proportions of naive CD8 (median 3.7% versus 1.9%; P=0.002) and naive CD4 T cells (16.0% versus 10.7%; P=0.019) and a lower memory-to-naive CD8 ratio (median 2.1 versus 4.5; P=0.005), together with fewer dendritic cells and naive B cells (Supplementary Fig. 8; Supplementary Table 1). Patient-balanced density maps of the microenvironment embedding showed the same pattern (Supplementary Fig. 9). No difference remained significant after correction across 111 comparisons (minimum q=0.11), and these observations are hypothesis-generating.

### Clinical variables and survival endpoint assessment

The descriptive comparison of laboratory measurements identified three associations at q<0.05 among 14 variables: lower rank-normalised recorded IgA, IgM and serum protein electrophoresis M-protein values in t(11;14) cases. Because these are total recorded concentrations with unreconciled units and isotype definitions, they were not interpreted as suppression of uninvolved immunoglobulins; full results are supplied.

The IA11 stand-alone survival file contained 1,112 patients, all linked to the second derived matrix. Among 971 informative paired records for each endpoint, OS times were identical in 215, all with concordant event flags; PFS times were identical in 353, including six discordant flags. The IA11 event flags corresponded exactly to the presence of the source event-time fields, and all event times agreed with their corresponding censored follow-up fields. These observations support flag direction in IA11 but do not establish the release, time origin or endpoint derivation of the later matrix. In the historical IA11 genotype-level analysis, 675 patients with complete covariates and informative IA21 baseline annotation were included (132 t(11;14)-positive; 130 OS and 251 PFS events overall). The fitted constant-hazard-ratio estimates were 0.90 for OS (95% CI, 0.54–1.49) and 1.10 for PFS (95% CI, 0.79–1.54). There was evidence against proportional hazards for the genotype in both models (Schoenfeld rank P<0.001), so these estimates should not be interpreted as constant prognostic effects. No expression-based prognosis analysis was performed.

### Institutional feasibility of protein-level replication

The institutional clinical worksheet contained 519 rows with both name fields recorded, corresponding to 359 provisional normalised identity keys, including 170 with an MM diagnosis label. Eight of these 170 keys had a recorded mention of t(11;14) (12 keys across all diagnosis groups); the remaining keys cannot be classified as t(11;14)-negative without review of the original FISH reports. The 2020 archive contained 70 distinct historical identifiers with positive numeric values in the plasma-cell ADAM17 field. The same 70 identifiers and values were present in a second worksheet and were counted once. Only 17 distinct numeric values were recorded across the 70 entries, requiring verification against original cytometry files and laboratory records. The historical identifiers could not be linked reliably to genotype-specific clinical records. The 2019 workbook likewise did not provide genotype-specific annotation for its recorded ADAM17 measurements. Consequently, no genotype-stratified protein estimate, hypothesis test or clinical validation is reported. These institutional data establish a route for further sample-level reconciliation, not an independent positive replication of the CoMMpass result.

## Discussion

The central result of this analysis is a transcriptional programme anchored on ADAM17 that reproduced across four differently annotated cohorts, including one with FISH-defined t(11;14) and one with molecular-subgroup annotation, and that is only partly accounted for by the B-cell-like differentiation state of the subgroup. The profile extended beyond *CCND1*: increased *ADAM17*, *CREBBP* and *GABARAPL1* and reduced *NCAM1* and *GPRC5D*, whereas BCMA transcript abundance showed no consistent association. In CoMMpass, these associations emerged from expression structure estimated without genotype labels, and the M1 score remained associated with t(11;14) after removal of *CCND1* and three candidate genes; its membership and fixed loadings were not tested externally. *ADAM17* ranked 205th and 186th among the genes increased in t(11;14) in the two cohorts with genome-wide data, within the upper few per cent of the expressed transcriptome, and in two of three cohorts its increase persisted after adjustment for a B-cell-like expression score, suggesting that it is not merely a correlate of the differentiation state that characterises t(11;14) disease. The genotype-dependent *GABARAPL1*–*ADAM17* slope replicated only with FISH-defined genotype and should be regarded as unconfirmed. The weak separation of modules and within-genotype clusters argues for continuous heterogeneity rather than discrete molecular subtypes.

These findings complement, rather than reproduce, existing classifications. Genome-wide CoMMpass profiling has defined refined expression subtypes,^1^ and single-cell studies have linked B-cell-like differentiation states to BCL2 dependence in t(11;14).^2,3^ A 70-transcript panel cannot recover those classifications; instead, it places specific membrane, trafficking and chromatin-associated transcripts in a genotype-anchored context. The higher *MS4A1* and lower *CCND2* expression of the CCND1-high cases in the Ramberger cohort are consistent with the B-cell-like features described in this subgroup.

*ADAM17* was the most robust finding. ADAM17 regulates ectodomain shedding and inflammatory signalling,^18^ with maturation and activation dependent on its iRhom complex.^19^ In MM, circulating ADAM17 has been related to disease stage and T-cell features,^20^ and other ADAM-family members to proliferation signalling and progression,^21^ while our earlier review placed ADAM17 at the centre of the myeloma sheddome.^8^

Increased *ADAM17* transcript in all four cohorts provides a rationale to measure mature ADAM17, its catalytic activity and the release of its substrates in t(11;14) disease; transcript abundance alone does not establish any of these. The genotype-dependent coupling of *GABARAPL1* and *ADAM17* observed in CoMMpass replicated only with FISH-defined genotype (GSE116294) and not in the Ramberger cohort or GSE2658; given the limited power of these cohorts for interactions, we regard it as unconfirmed.

A central question for any bulk-derived signature is whether it reflects the tumour cells or contaminating cells. The question is particularly relevant here because *ADAM17* is abundantly expressed by myeloid cells. The single-cell data provide strong support for a plasma-cell origin. First, pseudobulks containing only plasma cells confirmed the bulk CoMMpass findings for all six transcripts. Second, when the same transcripts were examined across the other bone marrow compartments, several were clearly expressed, yet none that could be tested differed between patients with and without t(11;14). The presence of a transcript in other cells is therefore not the source of the genotype effect: for contamination to produce it, the degree of contamination would itself have to depend systematically on t(11;14), for which we found no indication.

The paired contrasts also support the structure already suggested by the bulk data, in which two separate lines are distinguished rather than one. *ADAM17*, *GABARAPL1*, *CREBBP* and *NCAM1* showed a genotype effect that was specific to plasma cells relative to other compartments. The therapeutic targets *GPRC5D* and *TNFRSF17* were reduced in plasma cells, but without established specificity, and the *TNFRSF17* reduction depended on the multiplicity family. We interpret this as confirmation of an existing distinction, not as a new finding. For *GPRC5D* in particular, specificity is not established rather than absent, because its near-complete lack of expression in other compartments leaves the contrast underpowered.

The same analysis showed that t(11;14) plasma cells express more B-cell genes, including *MS4A1* (CD20) and *CD79A*. This is in keeping with the literature: CD20 was detected in 66% of myelomas with t(11;14) but in only 4% of those without,^17^ CD20 and *PAX5* characterise one of the two expression subgroups with *CCND1* or *CCND3* activation,^11^ and B-cell-like states have been described in t(11;14) disease.^2,3^ The increase was selective, sparing *CD19* and *CD22*; mature B cells were not more abundant in the marrow of these patients; and nearly all CD20-positive plasma cells in t(11;14) disease expressed *CCND1*, unlike mature B cells. Together, these observations support a property of the t(11;14) plasma cells rather than an admixture of B cells. *ADAM17* was not adjusted for the B-like score at single-cell level. Because these patients belong to the discovery parent study, the single-cell analysis establishes the cellular origin of the findings rather than adding a further independent replication.

*GABARAPL1* localises to autophagic vesicles,^7^ and GABARAP-family proteins participate in autophagosome maturation and trafficking.^22^ In MM, loss of the paralog GABARAP disrupts calreticulin exposure and immunogenic responses to bortezomib.^23^

The replicated increase in *GABARAPL1*, together with increased *PATJ* and *SRC* in the Ramberger cohort and in the pooled external analysis, motivates measurements of autophagic flux, protein trafficking and polarity in t(11;14) cells, with experimental discrimination between ATG8 paralogs.

*CREBBP* had the strongest association after *CCND1* in CoMMpass and replicated in GSE116294 and GSE2658, but increased only non-significantly in the Ramberger cohort (0.29 SD; 95% CI, −0.12 to 0.70), which may reflect its smaller size, the absence of covariate adjustment or differences in RNA profiling. CBP/EP300 bromodomain inhibition reduces IRF4 and MYC transcription,^5^ p300 catalytic inhibition suppresses IRF4-dependent activity,^6^ and CBP/p300 degraders show preclinical activity in MM.^24,25^ The present data, however, do not establish preferential dependence on CBP/p300 in t(11;14) disease, and *CREBBP* was not specific to t(11;14) among the *IGH* translocations.

The immunotherapy target transcripts carry the most direct clinical implications. Reduced *GPRC5D* transcript abundance in CoMMpass t(11;14) cases was also observed in the external *CCND1*-high group, and in two of three external cohorts the reduction persisted after adjustment for the B-like score (Fig. 5). The pooled external estimate is about twice the adjusted CoMMpass estimate, which is expected because the external comparisons were unadjusted: GPRC5D expression increases with gain(1q21),^26^ a lesion for which only the CoMMpass models could account, so part of the larger unadjusted difference may reflect 1q status rather than the translocation itself. GPRC5D-directed T-cell engagers can select genomic and non-genomic routes of antigen escape; reduced *GPRC5D* expression and accessibility of its regulatory regions in t(11;14) MM have also been described,^27^ supporting prospective measurement of GPRC5D surface density before and during GPRC5D-directed therapy and evaluation of t(11;14) as a candidate stratification variable in response studies. Whether lower transcript abundance translates into lower surface antigen density, or into different response or escape kinetics, cannot be determined from these data. In contrast, the CoMMpass reduction in BCMA transcript abundance was not confirmed in any of the three external cohorts or in the pooled analysis (−0.08 SD; 95% CI, −0.29 to 0.13); BCMA is shed by γ-secretase,^28^ and neither surface nor soluble BCMA was measured, so these data provide no basis for genotype-based expectations of BCMA-directed therapy. Independent profiling has found BCMA to be expressed in almost all patients and comparatively uniform across cytogenetic subgroups,^26^ which is consistent with the null external estimate. Within t(11;14) cases, *ADAM17* and *GPRC5D* were not inversely correlated, and in the Ramberger cohort the correlation was positive (ρ=0.55); these data therefore give no support to a direct relationship between the two within the subgroup, and GPRC5D is not an established ADAM17 substrate. Reduced *NCAM1*, encoding CD56, is relevant to flow cytometric immunophenotyping, in which CD56 is commonly used to discriminate clonal plasma cells.

Recent clinical evidence sharpens the distinction between replication and clinical utility. An IMWG registry analysis presented at ASH 2026 examined t(11;14) in talquetamab-treated RRMM, while a separate ASH report associated treatment-naïve GPRC5D-low/negative disease with primary refractoriness to GPRC5D-directed T-cell redirection.^29,30^ Together with the published molecular evidence for GPRC5D antigen escape, these findings place reduced GPRC5D expression in a known biological context rather than establishing its novelty here. The main contribution of the present analysis is the reproducible ADAM17-associated transcriptional phenotype across differently annotated cohorts. A comparison of genotype-associated outcomes across BCMA- and GPRC5D-directed agents, with harmonised clinical covariates and independent measurements of antigen density, would address a distinct clinical question. ADAM17 transcript abundance must not be interpreted as catalytic activity, or as evidence of ADAM17-mediated cleavage of GPRC5D or BCMA.

*BCL2* findings differed between datasets: the association was weak and matrix-dependent in CoMMpass but clear in the Ramberger cohort (0.59 SD; 95% CI, 0.18–1.00) and in the pooled external analysis (0.42 SD; 95% CI, 0.26–0.59), in line with the established relationship between t(11;14), B-cell-like states and BCL2 dependence.^2,3^ Todoerti et al. reported higher *BCL2*-to-*BCL2L1* and *BCL2*-to-*MCL1* ratios in t(11;14) MM than in primary plasma cell leukaemia;^10^ in the external cohorts, the *BCL2*-to-*BCL2L1* ratio was higher in t(11;14) disease in all three cohorts and the *BCL2*-to-*MCL1* ratio in two (Fig. 6), in agreement with that report. BCL-2 protein also varies with disease site, being higher in extramedullary than in bone marrow plasma cells,^31^ and stromal signals, including fibroblast-derived exosomal miRNAs and mitochondrial transfer through tunnelling nanotubes, shift the balance between pro- and anti-apoptotic proteins in myeloma cells.^32,33^ Transcript ratios in bulk samples therefore capture only part of apoptotic priming, and genomic determinants of venetoclax resistance^4^ were not assessed. Transcript-level *BCL2* data should not be used to select patients for venetoclax.

All four cohorts profiled CD138-enriched cells, but residual non-malignant cells and microenvironmental interactions, including fibroblast-derived extracellular vesicle cargo,^32^ stromal mitochondrial transfer^33^ and the spatial organisation of antigens and immune cells,^31^ may influence bulk measurements. In the Ramberger cohort, RNA–protein correlation was moderate overall but higher for cell surface proteins and proteins affected by translocations.^9^ The single-cell analysis reported here makes such cells an unlikely source of the principal differences, which were reproduced in plasma cells alone and absent from the other testable compartments; protein-level testing in the Ramberger dataset and single-cell analysis in an independent genotype-annotated cohort are the logical next steps.

This study has limitations. The selected panel, including the omission of JAM-family measurements, is not a transcriptome-wide sample, and the CoMMpass analysis extends earlier work using overlapping matrices. Expression units, release identity and sampling time points of the derived CoMMpass matrices remain unresolved, and the complete concordance of paired IA21 calls does not establish annotation independence.

The holdout evaluation, the filter for adequately represented lesions and the selection of candidate genes followed prior inspection of the cohort, and multiplicity was controlled within defined families rather than across the whole workflow. Conditioning on transcripts downstream of the translocation may distort associations, phenotype-related covariates do not measure tumour purity, and the triple-high logistic estimate is imprecise. In the Ramberger cohort, CCND1 expression was used as an unverified proxy for t(11;14); misclassification and shared differentiation-related expression could influence concordance. Clinical covariates were not linked, that cohort was modest (25 versus 73 patients), and only RNA was analysed. The complete M1 module and its fixed loadings were not externally evaluated. Non-significant BCMA and interaction estimates do not demonstrate equivalence. The bulk discovery and single-cell data derive from the same resource, CoMMpass, so their agreement is not independent replication; the overlap between the two sets of patients was not quantified. The single-cell analyses relied on the original cell annotations and were not adjusted for clinical variables or co-occurring lesions, and the microenvironment comparisons were underpowered for small differences. Finally, the historical survival comparison showed non-proportional hazards, and no expression-to-outcome analysis was possible; clinical risk assessment would require verified baseline sampling, therapy, disease distribution and endpoint definitions, as illustrated by circulating tumour DNA studies.^34^ No functional, drug-response or protein data were available, so causal, prognostic and treatment-selection claims cannot be made. In GSE2658, molecular subgroups were themselves derived from expression and CD-2 includes a minority of t(6;14) cases; GSE116294 contained only 12 t(11;14) cases; the external cohorts were analysed without covariate adjustment, so their larger GPRC5D estimates may partly reflect gain(1q21) and other lesions that the CoMMpass models absorbed; and the B-like score used a marker set chosen for this analysis rather than a validated signature. The Baccelli audit identified historical protein measurements and a separate cytogenetic registry but not a verified genotype-linked protein cohort; the repeated recorded values and provenance of the assay require source verification. These records provide neither a fifth molecular replication cohort nor clinical validation of a predictive biomarker. Analyses derived from CoMMpass share a single parent study, so concordance among them reflects internal consistency and not independent replication.

## Conclusions

Across four cohorts, t(11;14) MM carries a reproducible transcriptional programme beyond CCND1, with increased ADAM17, CREBBP and GABARAPL1 and reduced GPRC5D and NCAM1, whereas BCMA transcript abundance showed no consistent association and genotype-dependent GABARAPL1–ADAM17 coupling is unconfirmed. Increased ADAM17 is only partly explained by the B-cell-like differentiation state of t(11;14) disease. Single-cell data from CoMMpass support the bulk findings in plasma cells, with paired contrasts supporting preferential plasma-cell attribution of the ADAM17-associated programme but not establishing specificity for GPRC5D or TNFRSF17. These findings prioritise two separate lines of work rather than one mechanism: protein-level study of ADAM17-dependent ectodomain processing, and prospective measurement of GPRC5D surface density in t(11;14) MM. They do not support genotype-based selection of immunotherapy, and they provide no evidence that ADAM17 acts on GPRC5D or BCMA.

## Declarations

Ethics approval and consent to participate: This study comprises secondary analyses of de-identified data from the MMRF CoMMpass study (NCT01454297), publicly available GEO datasets (GSE222727, GSE116294 and GSE2658), and processed CoMMpass single-cell data from the MMRF Immune Atlas (Zenodo, doi:10.5281/zenodo.11150168). The institutional feasibility assessment is reported only in aggregate; no verified patient-level genotype-protein linkage is reported. The institutional observational study (protocol OMICA SPAZIALE) received a favourable opinion from the Local Ethics Committee of the IRCCS Istituto Oncologico Gabriella Serio, Bari, Italy, on 30 September 2024, and was authorised by the University Hospital Policlinico of Bari (Director General Resolution No. 1448, 25 November 2024; institutional protocol No. 76514, 7 October 2024), under the scientific responsibility of Antonio Giovanni Solimando. Secondary analyses are subject to the applicable source data-use conditions.

## Consent for publication

Not applicable.

## Availability of data and materials

**Clinical and molecular data derive from the MMRF CoMMpass resource (**https://research.themmrf.org/**; dbGaP phs000748); access to the original files is subject to applicable data-use conditions. The original patient-level matrices, IA21 marker file, IA11 survival file and public-identifier crosswalk remain in the restricted research workspace. The reproducibility materials described for this study comprise the aggregate estimates, the interaction screen, sensitivity analyses, the endpoint provenance audit, the fixed module memberships and loadings, and the scripts needed to reproduce the aggregate analyses from the authorised source matrices. Validation data are publicly available from GEO (GSE222727, GSE116294 and GSE2658); the external estimates are provided in Additional files 1 and 2. The Baccelli source workbooks and any future identity crosswalk are institutionally restricted and must not be distributed with the public reproducibility archive. The processed single-cell RNA-sequencing object of the MMRF Immune Atlas14 was obtained from Zenodo** (doi:10.5281/zenodo.11150168)**, where it is available subject to the access conditions stated there; the corresponding raw data and clinical information are available under controlled access from the MMRF Virtual Lab (**https://mmrfvirtuallab.org**); molecular annotations are from Skerget et al.1 The file analysed was DISCOVERY_ONLY_MMRF_IA_zenodo_public_simplified.rds (17,502,564,708 bytes; MD5 3db671170cd8a050234a7b5680c2a0d0). The single-cell analysis report and associated scripts are maintained by the analysing co-author. Independent end-to-end replay of the bulk and single-cell analyses has not been verified for this manuscript version; access to source matrices, scripts and software versions is required for reproduction. Aggregate single-cell estimates are provided in Additional files 3 and 4.**

## Authors’ contributions

Antonio Giovanni Solimando: conceptualization, methodology, investigation, resources, supervision, project administration, funding acquisition, writing – original draft, and writing – review and editing. Alessandro Andriano and Cirino Botta contributed equally: methodology, formal analysis, investigation, visualization, and writing – review and editing. Gregorio Barilà: clinical interpretation and writing – review and editing. Giulia de Martino, Gabriele De Pascali, Vanessa Desantis, Giuseppe Dicuonzo and Federico Spataro: investigation and scientific review. All authors approved submission of the manuscript.

## AI disclosure

Generative AI tools were used for English language refinement and assistance with statistical script development. The authors take responsibility for the scientific content and for verification of the code and analyses.

## Acknowledgements

The authors thank the MMRF CoMMpass study participants and investigators, Ramberger et al. for making their RNA-sequencing data publicly available, and the School of Specialization in Allergology and Clinical Immunology, University of Bari Aldo Moro, Bari, Italy, for its support.

## Related work

**A related NT5E/GPRC5D manuscript uses overlapping CoMMpass-derived matrices and reports the same ADAM17 effect estimate, confidence interval and adjusted p value as the present analysis, obtained from the same 420-coefficient screen. The two manuscripts are being prepared concurrently by overlapping author groups. The present analysis addresses t(11;14)-associated expression structure and external gene-level replication using an expression-based proxy. Both manuscripts are available to the editors and reviewers of either on request.**

## List of abbreviations

ARI: adjusted Rand index
BCMA: B-cell maturation antigen
BH: Benjamini–Hochberg
CI: confidence interval
CPM: counts per million
FDR: false discovery rate
FISH: fluorescence in situ hybridisation
GEO: Gene Expression Omnibus
HC3: heteroscedasticity-consistent covariance estimator 3
*IGH*: immunoglobulin heavy-chain locus
ISS: International Staging System
MGUS: monoclonal gammopathy of undetermined significance
MM: multiple myeloma
OR: odds ratio
OS: overall survival
PC: principal component
PCA: principal component analysis
PFS: progression-free survival
scRNA-seq: single-cell RNA sequencing
SD: standard deviation
SMD: standardised mean difference
TMM: trimmed mean of M values
TPM: transcripts per million
UMAP: uniform manifold approximation and projection

## Supplementary methods

### The procedures below were applied as described and are reported here in full; the main Methods section summarises each of them

#### Expression-only dimension reduction and module construction

The 767 complete 70-transcript profiles were randomly partitioned into 511 discovery and 256 internal holdout profiles (NumPy random seed 11142026). Neither clinical nor cytogenetic annotations were used for this partition or for constructing the scores. Global PCA was fitted to standardised log-transformed expression in the discovery subset. Parallel analysis compared ordered observed eigenvalues with the 95th percentile of the corresponding eigenvalues from 200 independently column-permuted matrices; components were retained consecutively until the first failed comparison. The holdout scores were obtained using the discovery centring, scaling and loadings and expressed in discovery-score SD units. The direction of each component is arbitrary.

To capture local expression structure, the 70 transcripts were clustered in the discovery subset by average linkage using the dissimilarity 1 − Spearman’s ρ. The use of first-component module scores is analogous to eigengene summaries used in coexpression analysis,^12^ although the present algorithm does not implement the WGCNA adjacency or topological-overlap procedure. Candidate partitions of two to ten modules were examined using the gene-distance silhouette and adjusted Rand index (ARI) in 250 bootstrap resamples of patients. The number of modules was chosen without reference to genotype: among partitions with at least three modules and no module smaller than three genes, the largest median bootstrap ARI was favoured, with silhouette as a tie-breaker. If no partition met the minimum-size criterion, the minimum was relaxed to two genes, then omitted only if necessary. For each selected module, the first component of its discovery-standardised expression was fitted, oriented so that the sum of loadings was non-negative, and projected unchanged into the holdout profiles. This score was scaled by its discovery population SD. All module memberships, weights, variance fractions and partition diagnostics were retained.

After construction of the scores, clinical and molecular data were linked by patient identifier. Complete-case linear models with HC3 standard errors included the six lesions, age per decade, sex and ISS stage; each retained component and module score was analysed against all six lesions. The full Benjamini–Hochberg families comprised 24 module–lesion and 66 component–lesion tests, evaluated separately within each split. Because the holdout included only one t(14;20)-positive patient, an additional, post hoc multiplicity analysis restricted each family to coefficients supported by at least ten positive and ten negative observations within the split (20 module–lesion and 55 component–lesion tests in the holdout). Sparse lesions remained adjustment variables; their coefficients were displayed descriptively. The q values and significance counts reported in the main text and Fig. 1e refer to these restricted families, not the full families. The emphasis is on projected holdout estimates; the discovery subset was used to construct the scores. The retrospective split was performed in a previously examined cohort and is not an independent validation set.

The 28-transcript module containing *ADAM17* was also scored after removing *CCND1*, *ADAM17*, both genes or the four transcripts *CCND1*, *ADAM17*, *CREBBP* and *GABARAPL1*. For each exclusion the first component was refitted in the discovery subset, keeping the original membership of all other genes fixed, and projected into the holdout; BH correction was applied to the five score comparisons. These are sensitivity analyses of a fixed module, not independent module discoveries. To describe variation within t(11;14) alone, the 131 positive complete cases underwent PCA with parallel analysis (150 permutations), followed by K-means clustering of retained component scores (k=2–6; 30 starts). Stability was assessed across 100 random 80% subsamples, comparing labels for common patients with the original partition using ARI. The best-silhouette partition was repeated after excluding candidate genes and after rank transformation, retaining the same number of components. Differences in the transcripts used to define clusters were described without inferential tests to avoid circular testing. No clinical classification rule was derived.

Ordinary least-squares regression was used to estimate the association between each transcript and t(11;14). Standardised expression was the dependent variable; t(11;14), the other five cytogenetic lesions, age (per 10 years), sex and ISS stage (II and III versus I) were included as covariates. Heteroscedasticity-consistent HC3 standard errors were used to calculate two-sided P values and 95% confidence intervals (CIs). Estimates represent differences in standard deviation (SD) units. The Benjamini–Hochberg procedure was applied to the 70 transcript-specific tests.^13^ False discovery rate (FDR) was set at 5%. The same procedure was applied separately to each sensitivity analysis and to the 19-transcript comparison. Extremely small probabilities that underflowed in machine arithmetic are reported as below numerical precision rather than as zero.

Conditional models were fitted with additional expression covariates: *SDC1*, *PECAM1* and *MKI67* (67 outcomes), *CCND1* alone (69 outcomes), or all four transcripts (66 outcomes). A transcript used as a covariate was excluded from the corresponding outcome set. These models assess conditional associations; they do not estimate causal effects independent of cyclin D1 or correct for measured tumour purity. Candidate interpretation was informed by the association scan rather than by a prospectively specified hierarchy.

#### Sensitivity to cohort definition and multiplicity

To assess the consequences of requiring complete data for all 70 transcripts, the primary models were repeated separately for each gene in all available patients with complete clinical and cytogenetic covariates. Within the clinical population with complete covariates, the distribution of age, sex, ISS indicators and cytogenetic lesions was compared between patients included in and excluded from the expression analysis. Standardised mean differences (SMDs), Mann–Whitney tests for age and Fisher’s exact tests for binary variables were calculated; FDR adjustment was applied across the ten comparisons. These comparisons evaluate observed covariate balance, not the assumption that missing expression values are missing at random.

The 70 gene-wise regression models were additionally fitted in the subset without t(4;14), t(14;16) or t(14;20), adjusting for the remaining lesions and clinical variables. Because the primary models already adjust for these rearrangements, this restriction tests sensitivity to the composition of the comparison group but is not an independent assessment of lesion specificity. Using informative FISH annotations, transcript-specific Mann–Whitney tests and rank-biserial effects were calculated without adjustment for other lesions, with FDR correction across 70 tests. To account for the previous inspection of all six lesions in these overlapping matrices, a separate Benjamini–Hochberg correction was applied across the 420 gene–lesion coefficients in the primary models. The difference between the t(11;14) regression coefficient and that of each of the three other *IGH* rearrangements was also estimated by linear contrasts with HC3 covariance estimates (210 tests, corrected together). These tests compare regression coefficients, not directly observed differences between mutually exclusive molecular subtypes.

Internal stability of selected estimates was evaluated by 1,000 non-parametric bootstrap resamples of the 651 complete cases, retaining the source-matrix standardisation and the original set of covariates. Percentile intervals and the fraction of bootstrap estimates with a positive sign were calculated for *CREBBP*, *GABARAPL1*, *ADAM17* and *MAPK3*. Principal component analysis (PCA) was performed on the 69 standardised expression variables remaining after removal of *CCND1* in the primary complete-case population. The first five components were examined descriptively; covariate-adjusted associations with t(11;14) were tested using standardised component scores, with correction across the five components. Component orientation is arbitrary. Neither resampling nor PCA constitutes independent validation.

#### Joint expression and genotype-dependent transcript associations

*CREBBP*, *GABARAPL1* and *ADAM17* were examined as secondary candidates after inspection of gene-wise associations, informed by effect size and biological relevance. *ADAM17* was also of prior biological interest from our earlier work on the myeloma sheddome. The three-transcript combination was not prespecified independently of these data. For each candidate, a high expression value was defined as a recorded value at or above the 75th percentile of the corresponding transcript among the 767 complete 70-transcript profiles. Binary joint expression variables were generated for each of the three pairs and for all three transcripts together. Logistic regression with HC3 standard errors was used to relate each joint expression variable to t(11;14), adjusting for the covariates in the primary model. The four tests were corrected as a family. Joint expression indicates concurrent abundance in the same patient record and does not identify expression in the same cell.

Within each genotype group, the observed number of patients with all three transcripts in the upper quartile was compared with the expected count under mutual independence, calculated as the product of the marginal high-expression proportions multiplied by the group size. In 10,000 permutations within each genotype, the two other binary transcript indicators were independently permuted with respect to the first, preserving their marginal frequencies; two-sided empirical P values were based on the absolute deviation from the expected count, including a plus-one correction. FDR correction was applied across the two genotype-specific tests. Continuous candidate expression relationships were evaluated by pairwise Spearman correlations of residuals after adjustment for the non-t(11;14) covariates that varied within each genotype, correcting across six correlations. In the complete cohort, linear models included an expression predictor, t(11;14), the original covariates and a predictor-by-t(11;14) interaction. The interaction estimates the difference in conditional slopes between genotypes. The three candidate-pair interactions were corrected together.

To assess whether the candidate interaction findings persisted under a broader multiplicity definition, all 4,830 directed transcript-pair interactions (70 predictors × 69 other transcript outcomes) were evaluated in the primary population. Regression coefficients and HC3 standard errors were calculated using a vectorised ordinary least-squares implementation with the same design matrix and asymptotic normal inference as the single-gene models. The two orientations of each pair estimate different conditional regression slopes; they were both included in the FDR correction. A significant interaction in one or both directions does not establish the direction of biological regulation. The *GABARAPL1*–*ADAM17* interaction was subsequently re-estimated with IA21 calls, rank-normal expression, exclusion of other *IGH* rearrangements, additional *CCND1*/*SDC1*/*PECAM1*/*MKI67* covariates, restriction to the overlapping central 5th–95^th^ percentile range of *GABARAPL1* in both genotype groups, and inclusion of a common quadratic term for the predictor. These post-selection sensitivity models were used to assess estimate stability, not to conduct additional independent hypothesis tests.

### Clinical annotation and endpoint provenance

For clinical context, 14 available laboratory variables were examined using rank-normal scores and the covariate structure of the primary model in patients with complete covariates and informative non-negative measurements for the variable of interest. Each variable required at least 100 informative observations and 15 positive cases. FDR correction was applied across these comparisons. Given the unresolved laboratory units and immunoglobulin isotype-specific interpretation, these analyses are descriptive and are not interpreted as evidence of immunoparesis or residual immunoglobulin production. Complete aggregate results, denominators and medians as recorded are provided in the supplementary material.

Survival provenance was assessed by matching the second derived matrix with the independently stored MMRF IA11 stand-alone survival file using the CoMMpass patient identifier. The IA11 OS and PFS flags were checked against the presence of event-time fields (ttos and ttpfs) and equality between event and censored follow-up times in event records. Derived OS/PFS times and flags were compared with the IA11 fields ttcos/censos and ttcpfs/censpfs, respectively, in informative paired records. Different releases can contain different follow-up durations and subsequently observed events. For clinical context only, separate genotype-level Cox models used IA11 follow-up and verified flag direction with IA21 baseline *CCND1*/*IGH* annotation and the available clinical covariates, with Efron handling of ties and FDR correction across OS and PFS. The relationship between Schoenfeld residuals for t(11;14) and log event time was assessed by Spearman correlation as a proportional hazards diagnostic. Expression-based survival models were not fitted because the RNA sampling time points could not be established. The historical clinical outcome analysis is not an assessment of the prognostic effects of the selected transcripts or a treatment-specific prediction.

Statistical analyses were performed in Python using NumPy, pandas, SciPy, statsmodels and scikit-learn. Aggregate outputs and analysis scripts are supplied. External replication analyses used scikit-learn, statsmodels and SciPy. Generative AI assisted with script development; the authors are responsible for verifying the code and analyses.

## Supplementary figure legends

Additional file 1. External replication estimates for the 16 selected transcripts in GSE222727 (CSV): mean difference in SD units, Welch 95% CI, P value, q values within the primary family and across all 16 transcripts, group sizes, median log2(TPM+1) and the corresponding CoMMpass information. commpass_effect_SD contains only available quantitative adjusted estimates; commpass_reported_pattern describes higher, lower or not statistically significant expression; commpass_source_type distinguishes quantitative estimates from qualitative codes. Blank quantitative cells indicate unavailable estimates, not zero effects. n_pos and n_neg refer to *CCND1*-high and other external cases, respectively.

Additional file 2. Cross-cohort estimates (CSV): group differences in each external cohort and sensitivity analysis, random-effects meta-analysis, *GABARAPL1*–*ADAM17* interaction, B-like-adjusted coefficients, within-t(11;14) correlations, BCL2-family comparisons and genome-wide ranks of selected genes.

Additional file 3. Single-cell estimates (CSV): plasma-cell and within-compartment genotype effects, paired compartment contrasts, B-like score, own-B similarity and marker tests.

Additional file 4. Microenvironment composition (CSV): all 111 comparisons with group medians, mean differences, rank-biserial effects, P and q values.

**Supplementary Figure 1.**
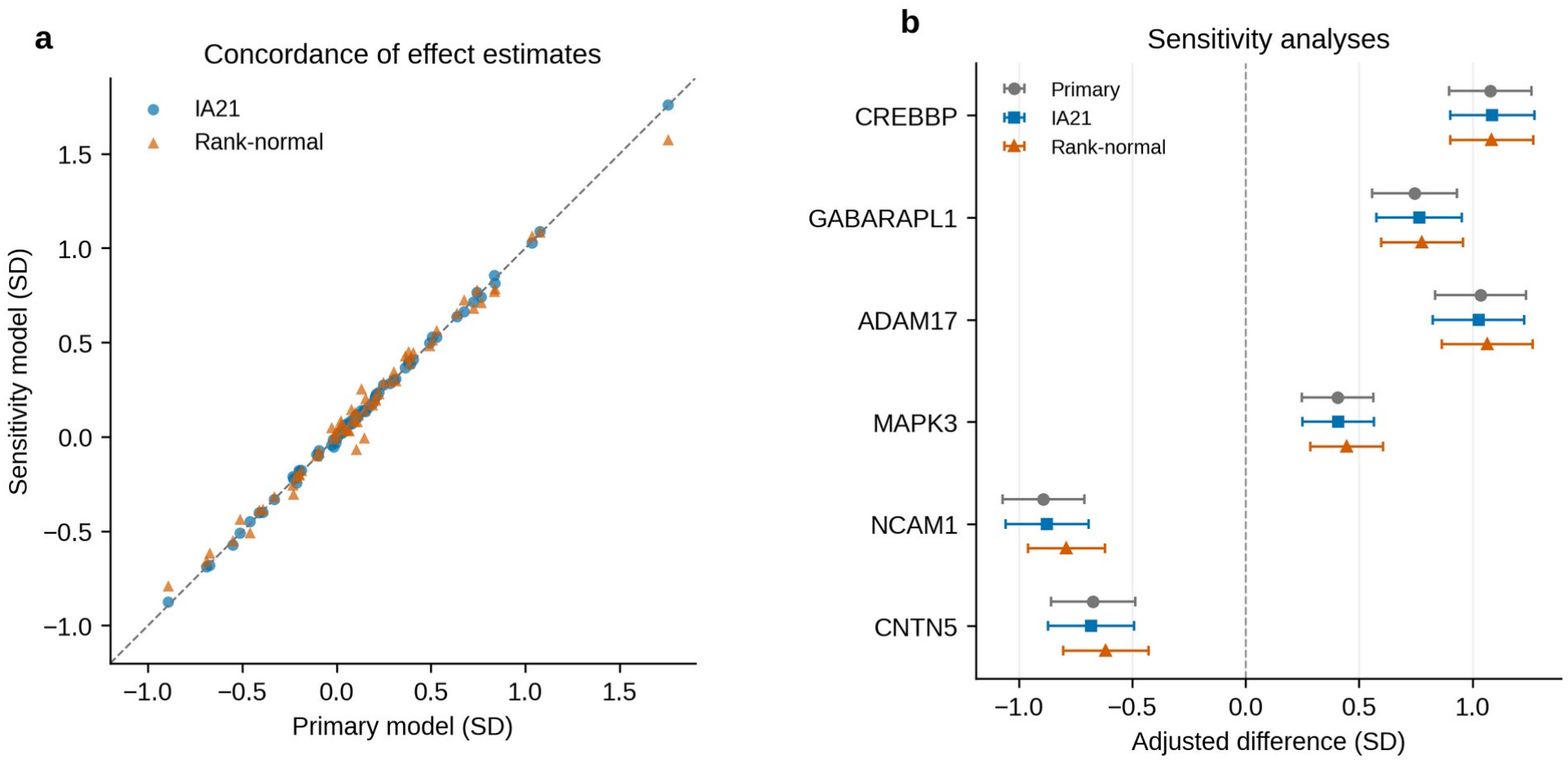
Sensitivity to molecular annotation and rank transformation. (a) Adjusted effects from the primary model compared with the IA21 sensitivity model (n=642) and rank-normal transformation (n=651). Each point is a transcript. Dashed line denotes identity. (b) Selected positive and negative associations with 95% CIs from the three analyses. IA21 and primary data overlap and do not provide independent validation.

**Supplementary Figure 2.**
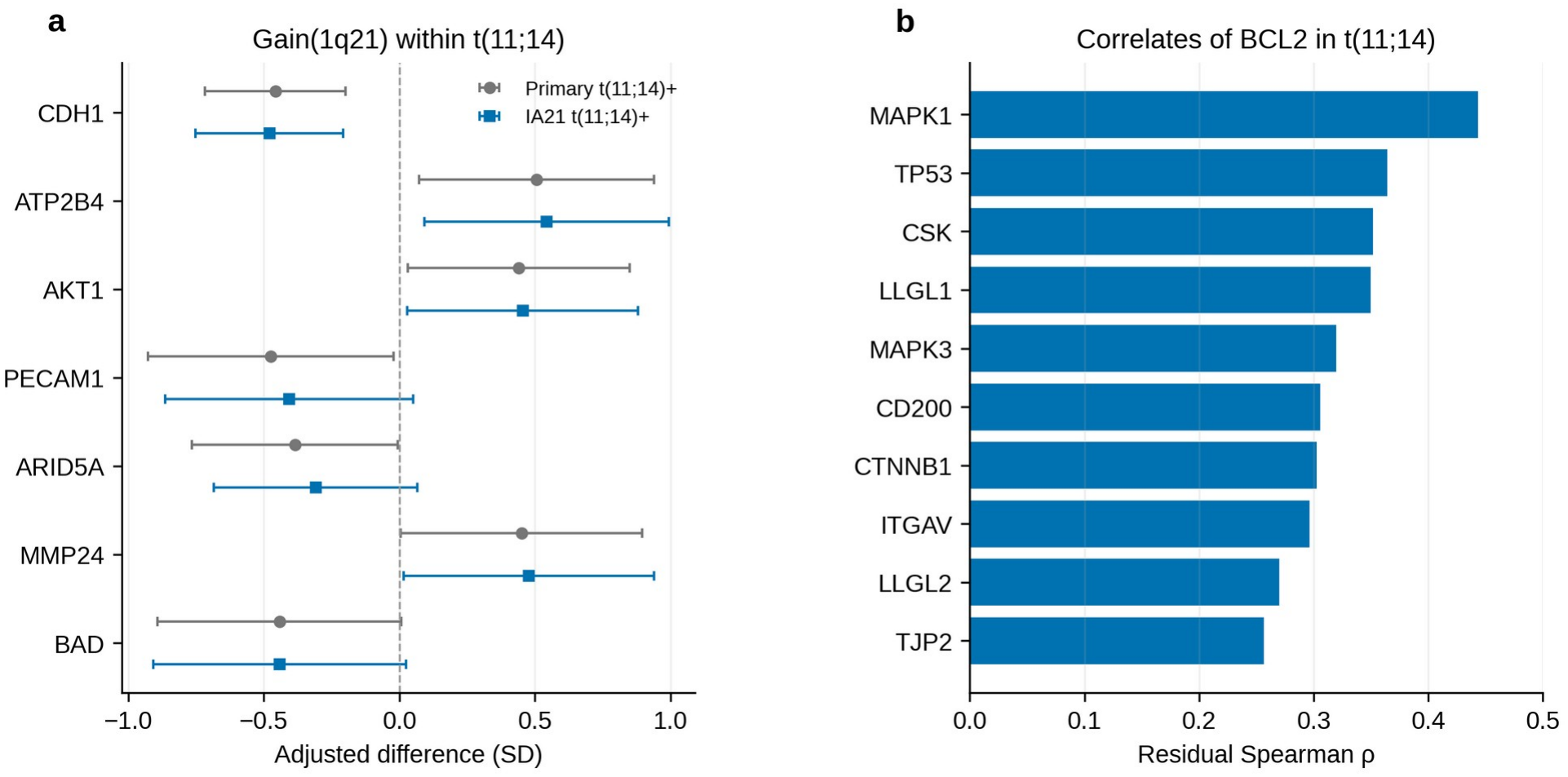
Expression associations within t(11;14) disease. (a) Associations with gain(1q21) among t(11;14)-positive cases (n=131; 32 with gain) and the corresponding IA21 subset (n=127; 31 with gain). Seven transcripts ranked by smallest nominal P value in the primary within-genotype analysis are displayed; only *CDH1* met q<0.05. (b) Ten residual Spearman correlations with *BCL2* ranked by smallest nominal P value in the primary t(11;14)-positive subgroup (n=131). The full set of 69 residual correlations and interaction tests is provided in the accompanying aggregate results. No interaction test met q<0.05.

**Supplementary Figure 3.**
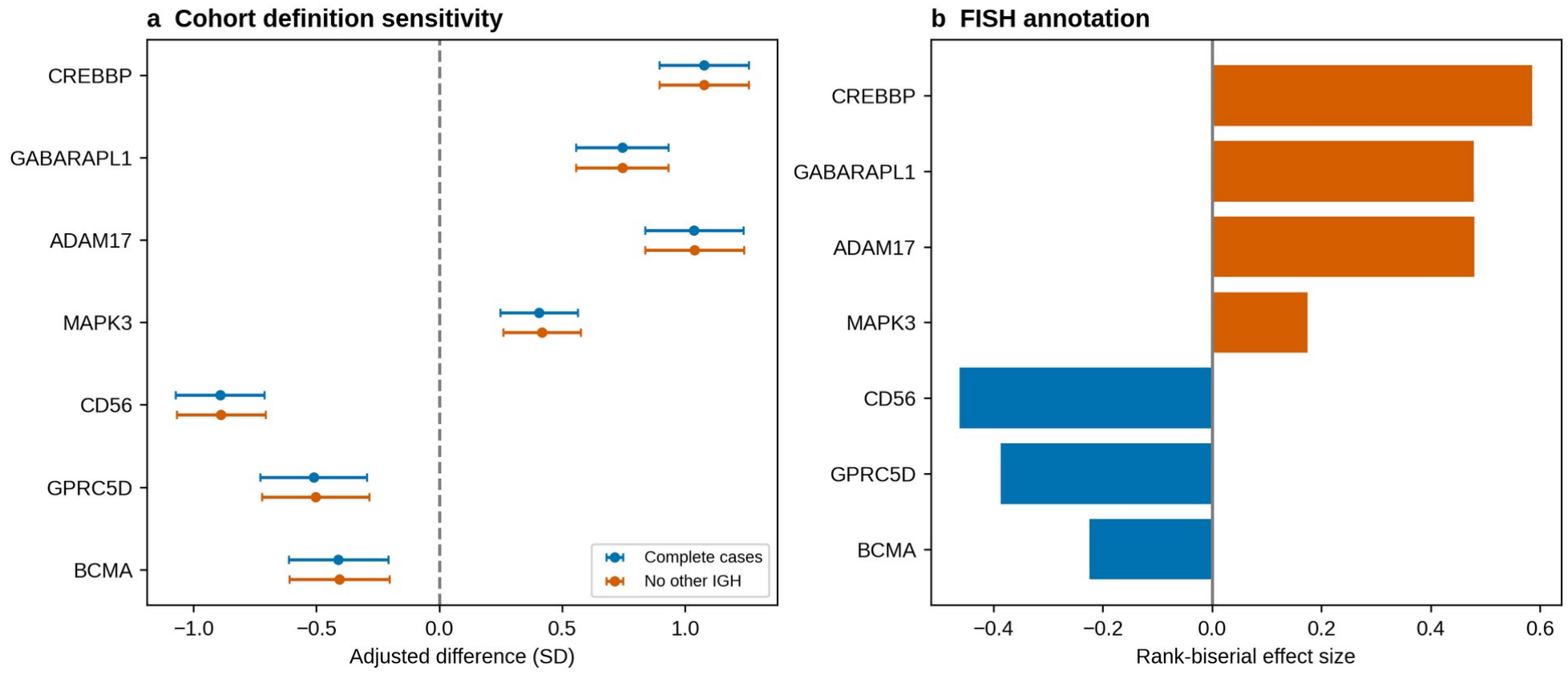
Robustness to cohort definition and FISH annotation. (a) Adjusted effects and 95% CIs for selected transcripts in the primary population (n=651) and after excluding other *IGH* rearrangements (n=532). (b) Unadjusted rank-biserial effects in the FISH-defined expression subset (44 positive and 131 negative). CD56 and BCMA in the figure denote *NCAM1* and *TNFRSF17* transcripts, respectively. These analyses compare overlapping cases and are not independent validation.

**Supplementary Figure 4.**
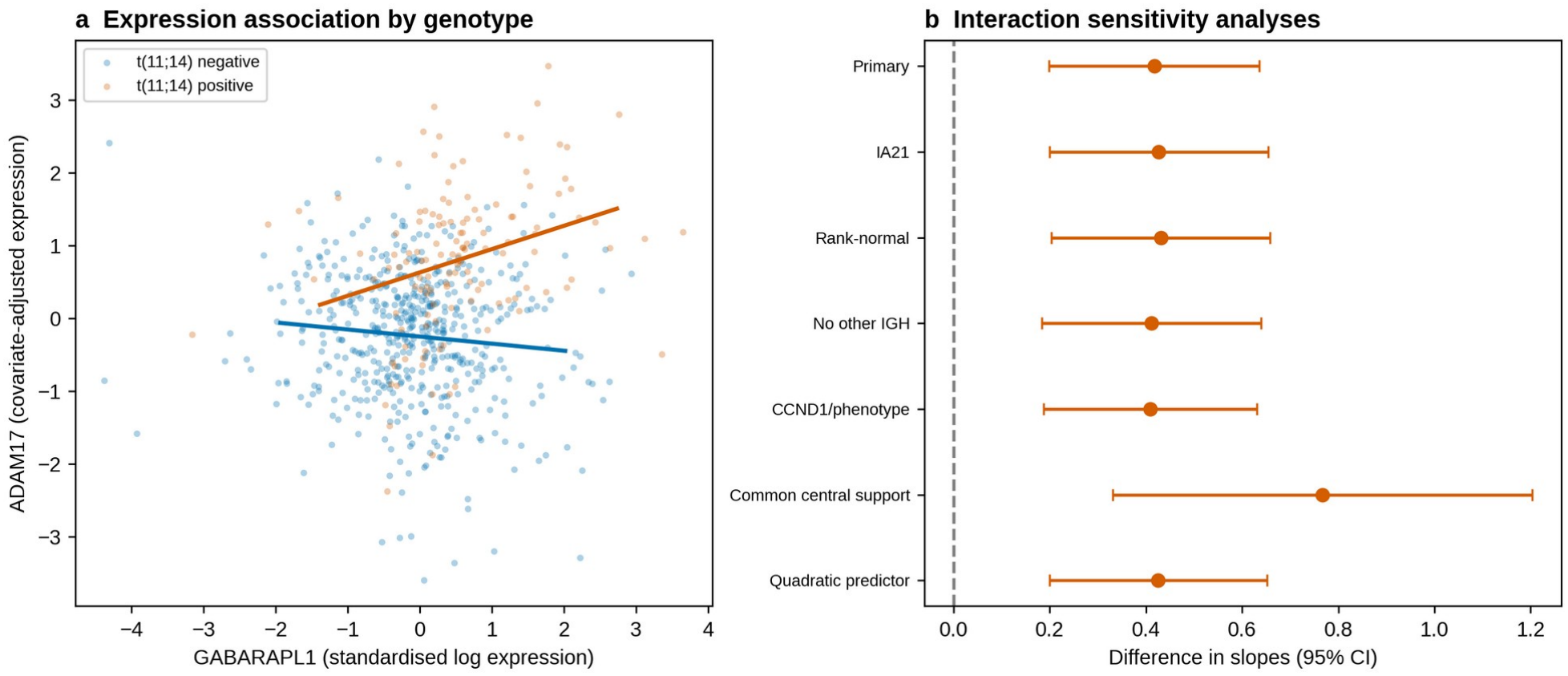
Genotype-dependent relationship between *GABARAPL1* and *ADAM17* in CoMMpass. (a) Standardised log-expression of *GABARAPL1* and *ADAM17* adjusted by holding the other clinical and cytogenetic covariates at their sample means. Lines represent the fitted genotype-specific slopes over the central observed predictor range. (b) Difference in slopes and 95% CIs from primary and sensitivity models. Rank-normal refers to inverse-normal expression; common central support restricts *GABARAPL1* to the overlapping central 5th–95th percentile range of both genotype groups. The interaction is statistical and does not imply biochemical regulation. This interaction was not reproduced in the Ramberger cohort or GSE2658 (Fig. 6h).

**Supplementary Figure 5.**
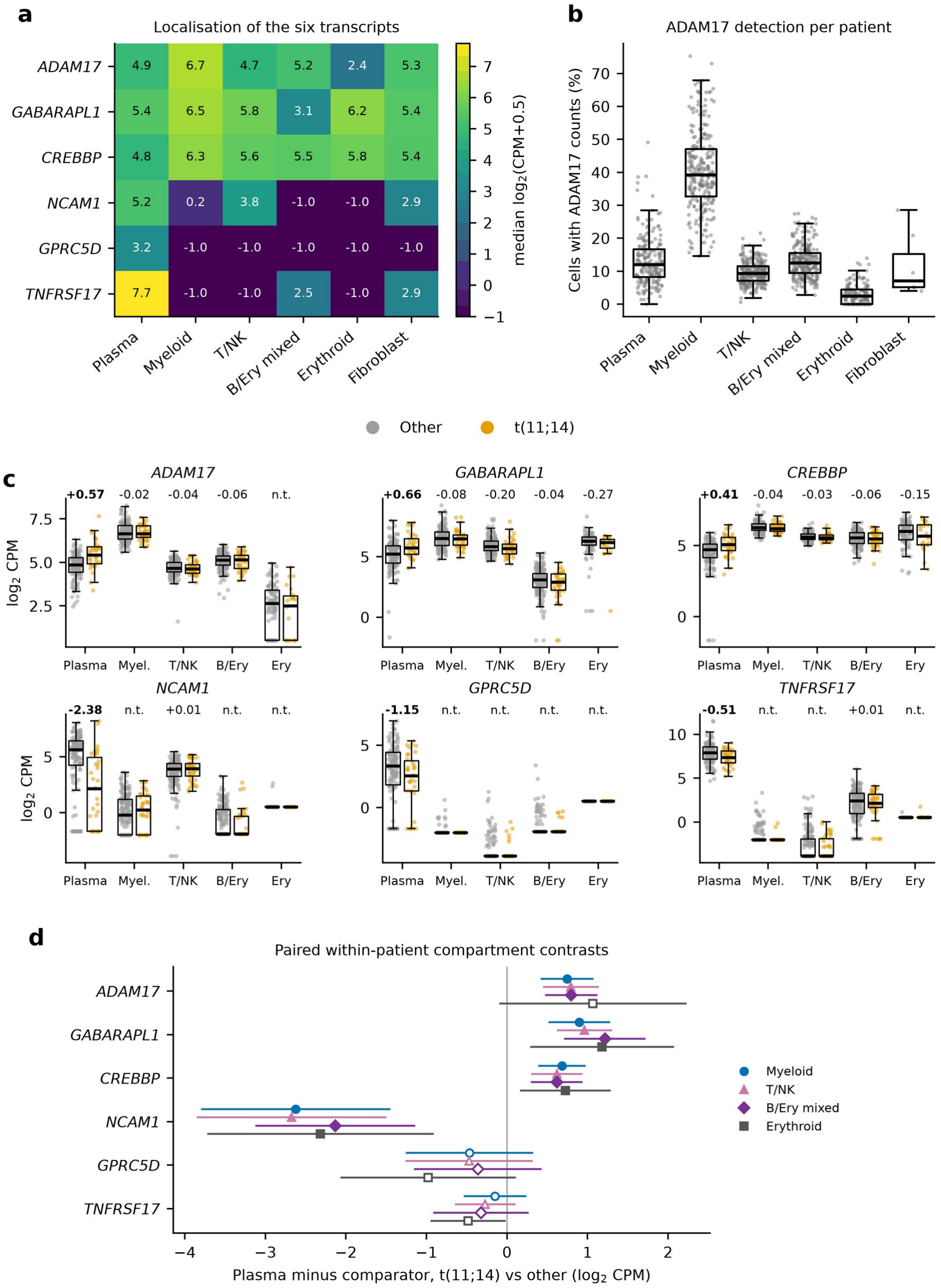
Cellular localisation of the six primary transcripts in baseline CoMMpass single-cell data. (a) Median patient-level log2(CPM+0.5) by compartment; −1.0 corresponds to a median of zero counts. (b) Percentage of cells with at least one *ADAM17* count per patient and compartment; detection depends on sequencing depth and is not a protein-positive fraction. The fibroblast compartment includes only seven eligible patients. (c) The six transcripts by compartment and genotype (TMM log2 CPM); values are within-compartment log2 fold changes, in bold for plasma cells; n.t., not tested (excluded by the expression filter). (d) Paired contrasts: genotype effect on the within-patient difference between plasma cells and each comparator compartment (HC3 95% CIs); filled symbols, q<0.05.

**Supplementary Figure 6.**
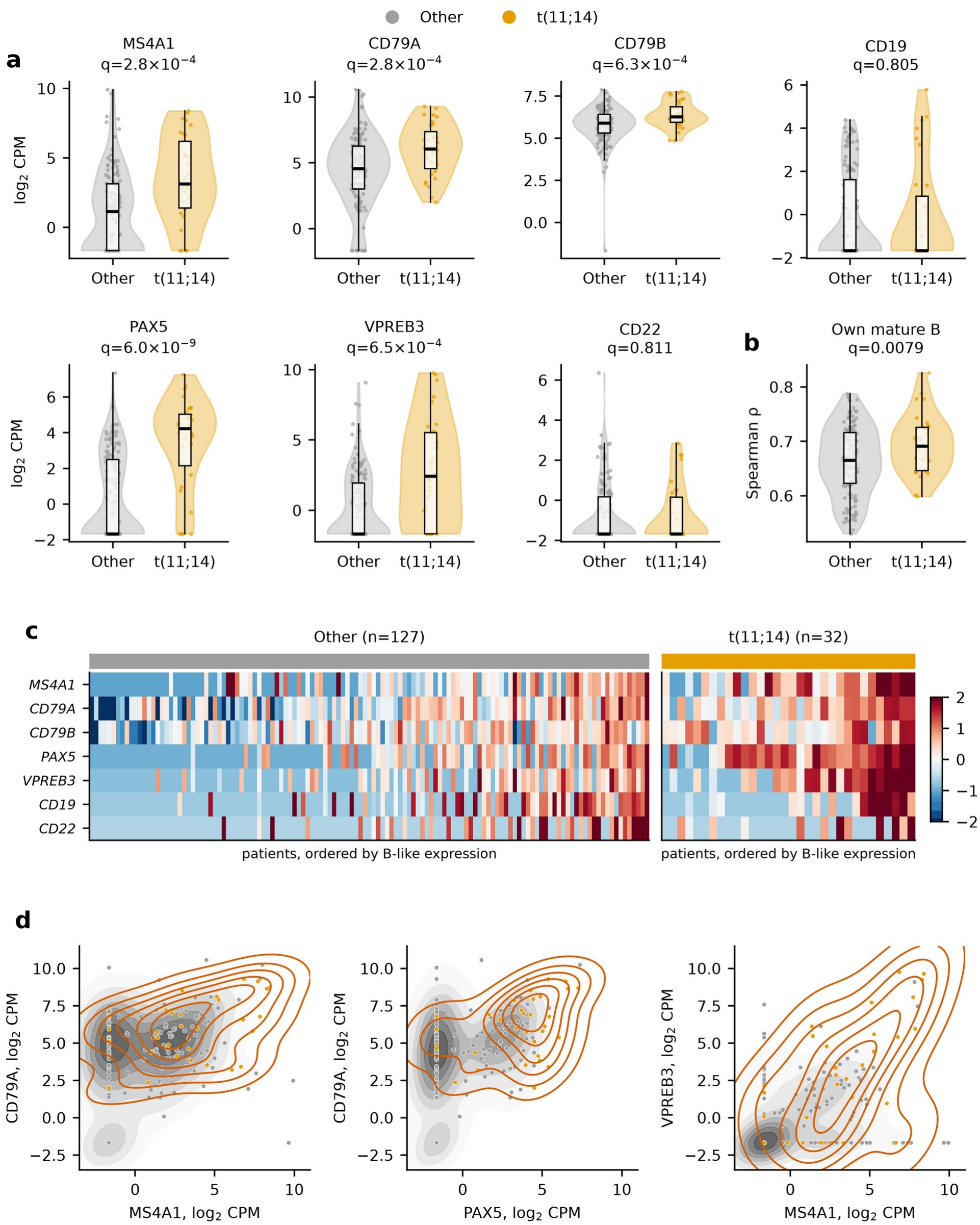
B-cell features of t(11;14) plasma cells. (a) The seven B-cell markers in plasma-cell pseudobulks of the 159 patients with paired mature B cells. TMM log2 CPM; q values from HC3 mean contrasts corrected across seven markers (post hoc). (b) Spearman correlation between plasma cells and the same patient’s mature B cells. (c) Expression of the seven markers in each patient (columns; z-score of log2 CPM across all 159 patients), ordered by mean z-score within each group. (d) Joint distribution of marker pairs across patients: kernel density for other patients (grey shading) and t(11;14) patients (orange contours). Points at the lower limit of each axis are patients with no detected counts.

**Supplementary Figure 7.**
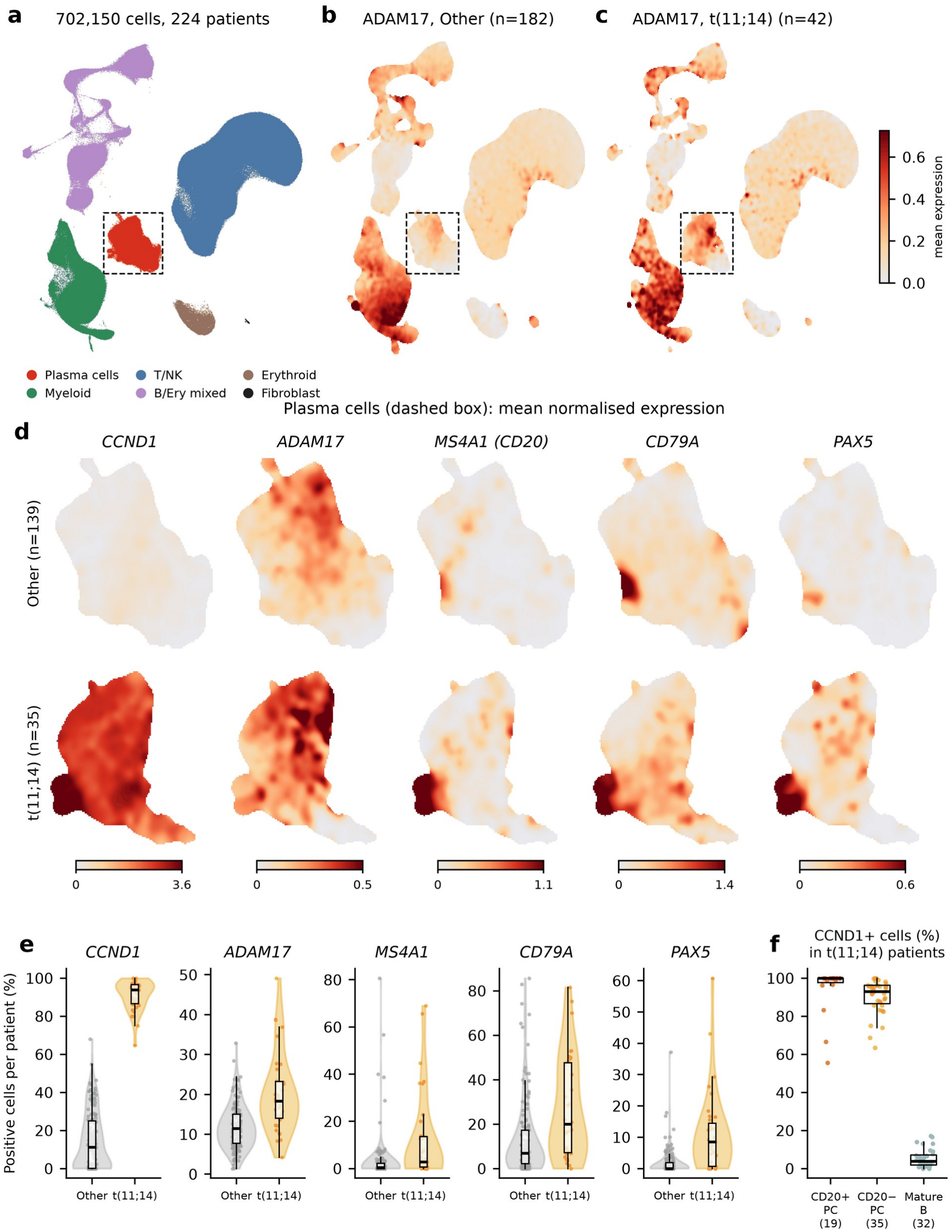
Plasma cells with and without t(11;14) in the single-cell embedding. (a) UMAP embedding of the source atlas showing 702,150 baseline cells from 224 patients, coloured by compartment; the dashed box marks plasma cells. (b,c) Mean normalised *ADAM17* expression across all compartments in patients without and with t(11;14). (d) Mean normalised expression of *CCND1*, *ADAM17*, *MS4A1* (CD20), *CD79A* and *PAX5* in plasma cells (139 other and 35 t(11;14) patients with at least 20 plasma cells); the two genotype groups share one colour scale per gene. In b–d, values are locally smoothed and each patient contributes equal total weight; sparsely populated areas are left blank. The CD20-high area at the lower left of the t(11;14) maps derives mainly from two patients. (e) Percentage of plasma cells with at least one count of each transcript, per patient. (f) Percentage of cells with *CCND1* counts in t(11;14) patients: CD20-positive plasma cells (patients with at least 5), CD20-negative plasma cells and mature B cells (patients with at least 20); the number of patients is given in parentheses (PC, plasma cells). Detection depends on sequencing depth; panels are descriptive.

**Supplementary Figure 8.**
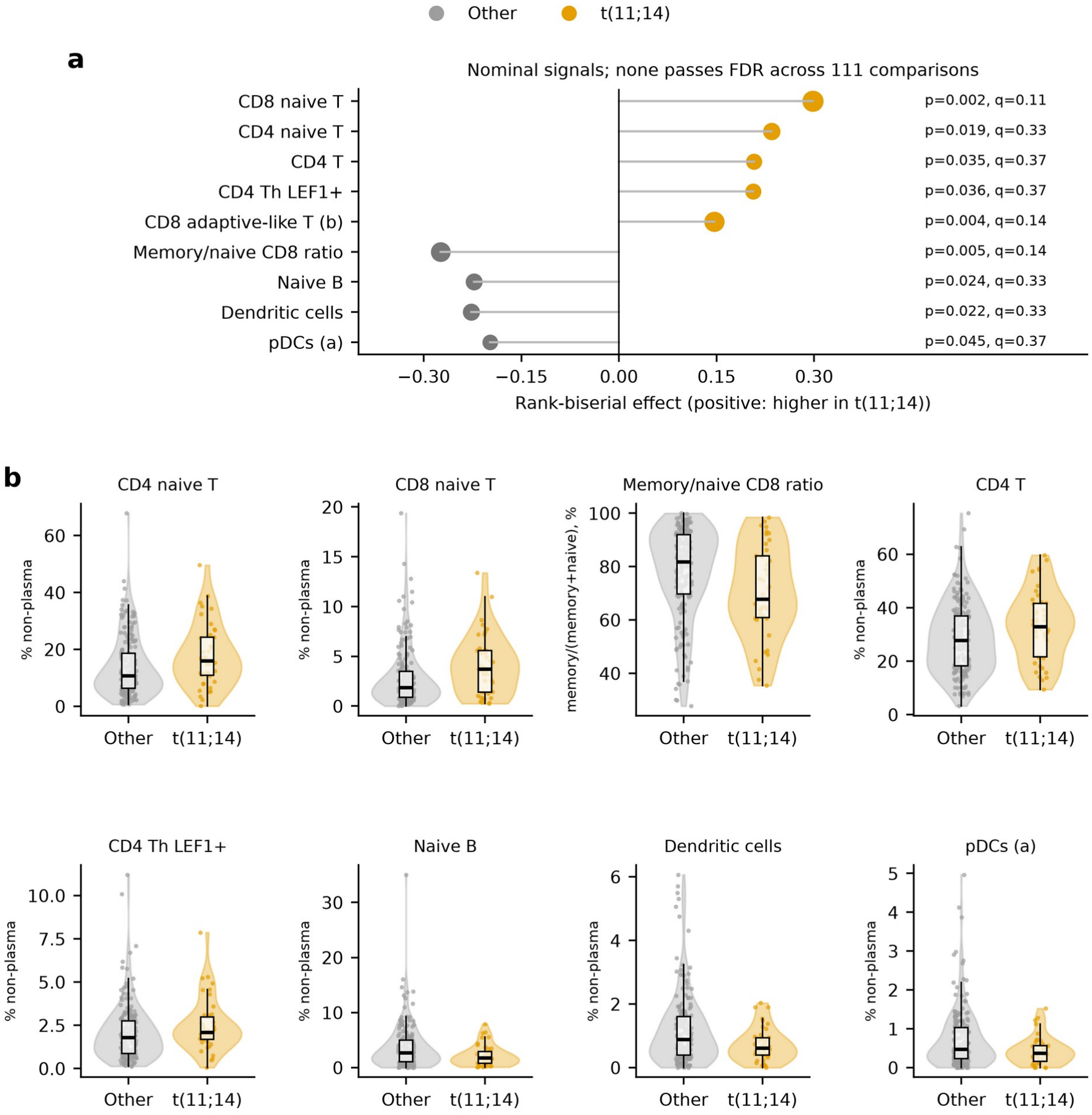
Exploratory microenvironment composition by genotype (182 other, 42 t(11;14) patients). (a) Rank-biserial effects for populations with nominal P<0.05; point size increases with −log10 P; none reaches q<0.05 across 111 comparisons. (b) Patient-level distributions for eight of these populations (the sparse CD8 adaptive-like subset, with zero median in both groups, is shown only in a). Memory-to-naive CD8 balance is plotted as memory/(memory+naive).

**Supplementary Figure 9.**
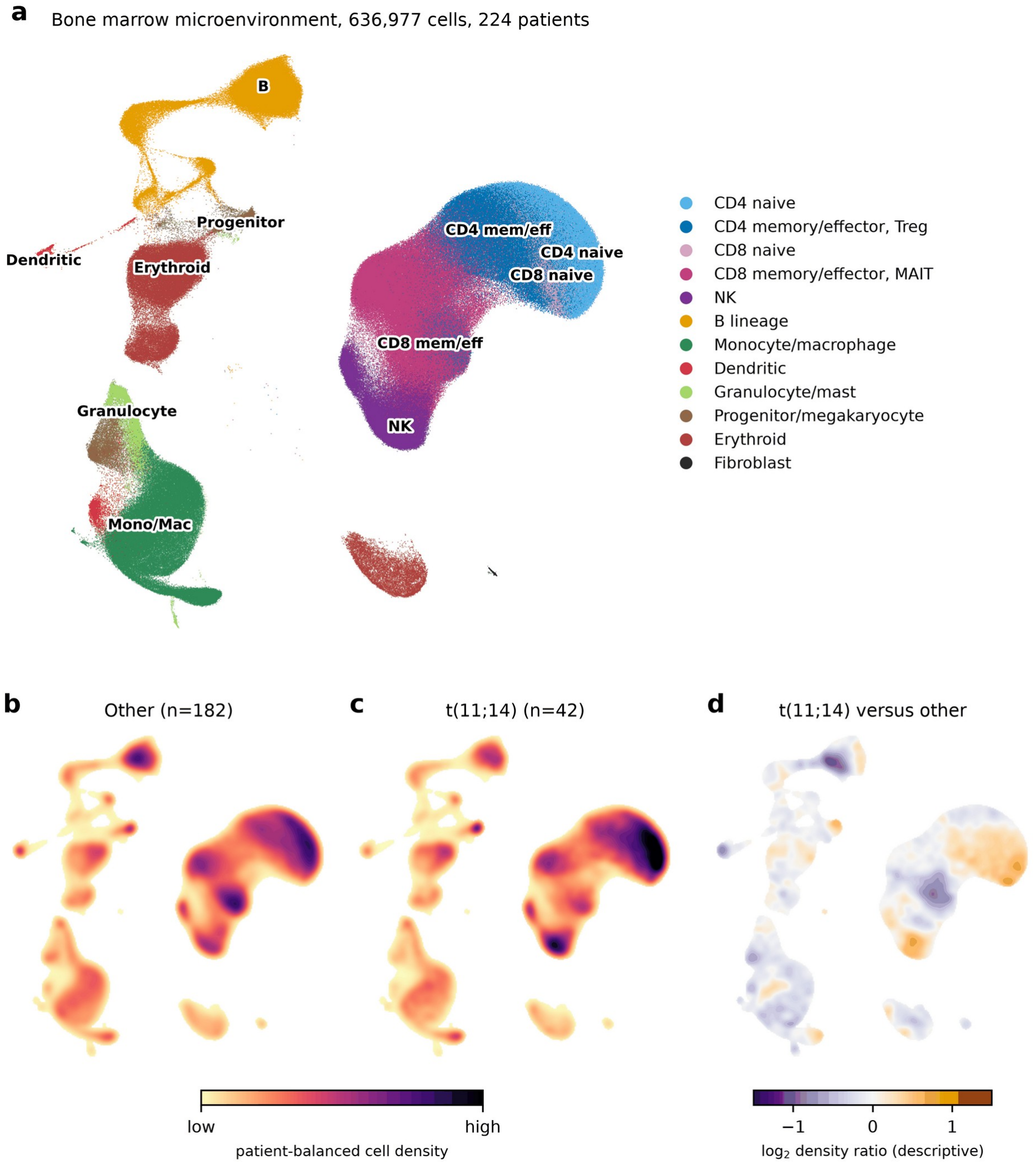
Bone marrow microenvironment by genotype. (a) Uniform manifold approximation and projection (UMAP) embedding of the source atlas showing 636,977 baseline non-plasma cells from 224 patients, coloured by lineage (grouped from the original annotations). (b,c) Cell density in patients without (n=182) and with (n=42) t(11;14), on a common scale; each patient contributes equal total weight. (d) Log2 ratio of the two densities (orange, higher in t(11;14); purple, lower). The maps are descriptive and were not tested; statistical comparisons are given in Supplementary Figure 8 and Additional file 4.

**Supplementary Table 1.** Exploratory nominal signals (P<0.05) from 111 comparisons; none reaches q<0.05. Twelve comparisons had nominal P<0.05; naive CD4 and naive CD8 T cells were each counted both as a cell population and as an aggregate and are listed once. Populations overlap and are not independent. Mean-difference intervals are bootstrap intervals and do not correspond to the rank-based P values. ᵃDetected in 9/42 t(11;14) and 13/182 other patients; both medians are zero. ᵇMedians are memory/naive ratios; the mean difference refers to memory/(memory+naive) in percentage points.

| **Population (% of non-plasma cells)** | **Median t(11;14)** | **Median other** | **Mean difference, points (95% CI)** | **P** | **q** |
|---|---|---|---|---|---|
| Naive CD8 T | 3.73 | 1.88 | 1.29 (0.31 to 2.33) | 0.002 | 0.11 |
| CD8 adaptive-like T (b)<sup>a</sup> | 0.00 | 0.00 | −0.03 (−0.14 to 0.03) | 0.004 | 0.14 |
| Memory/naive CD8 ratio<sup>b</sup> | 2.12 | 4.52 | −7.58 (−13.44 to −2.06) | 0.005 | 0.14 |
| Naive CD4 T | 15.96 | 10.74 | 3.79 (0.21 to 7.57) | 0.019 | 0.33 |
| Dendritic cells | 0.61 | 0.88 | −0.47 (−0.71 to −0.24) | 0.022 | 0.33 |
| Naive B | 1.76 | 2.70 | −1.48 (−2.34 to −0.67) | 0.024 | 0.33 |
| CD4 T | 32.95 | 27.72 | 4.60 (0.34 to 9.03) | 0.035 | 0.37 |
| CD4 Th LEF1+ | 2.10 | 1.80 | 0.41 (−0.11 to 0.95) | 0.036 | 0.37 |
| CD4 T including Treg | 34.95 | 29.74 | 4.78 (0.33 to 9.21) | 0.038 | 0.37 |
| Plasmacytoid DCs (a) | 0.37 | 0.48 | −0.30 (−0.45 to −0.14) | 0.045 | 0.37 |

